# *Meloidogyne* Mitochondrial Phylogeny: Establishing a New Species Identification Strategy for Root-Knot Nematodes

**DOI:** 10.64898/2026.12.11.773295

**Authors:** Mariam El Khatib, Paul Dahlin, Nik Susič, Barbara Gerič Stare, Ana Paula Zotta Mota, Etienne GJ Danchin

**Author notes:** These authors jointly supervised this work (Ana Paula Zotta Mota, Etienne GJ Danchin).

## Abstract

Root-knot nematodes (RKNs) belonging to the genus *Meloidogyne* are arguably among the most damaging polyphagous plant parasites. Phylogenetic relationships using nuclear markers among members of this genus, remain unresolved, mostly because of polyploidy in some species that most likely resulted from interspecific hybridization events. In this study, we assessed whether reconstructing the phylogeny of RKNs based on the maternally inherited mitochondria could overcome the limitations of nuclear markers and resolve relationships among different species. A total of 126 *Meloidogyne* mitogenomes from 15 different species were assembled from raw sequence data or collected from the NCBI database, followed by annotation and phylogenetic reconstruction using Maximum Likelihood. The results showcase the promising capacity of their mitogenomes to resolve relationships between different species, including those with complex polyploid hybrid genomes. Although most species formed monophyletic groups, the monophyletic status of some, namely *Meloidogyne arenaria* is questioned. Based on the phylogeny and multiple sequence alignment results, we identified a ∼5 kb region in the mitogenomes that presented a concentration of phylogenetically informative sites. This region constitutes a promising barcode for the accurate identification of these species. Primers were designed for this barcode region followed by successful amplification in representatives from the three main RKNs clades included in this study. This was complemented with *in-silico* phylogenetic placement of the barcode region on the reconstructed whole mitogenome phylogenetic tree. Based on our results we propose a new pipeline for accurate species identification in RKNs where this ∼5 kb region is amplified via long-PCR in an unknown *Meloidogyne* sample, sequenced via long-read sequencing and placed on the reconstructed mitogenome tree, allowing reliable species identification.

## Introduction

Root-knot nematodes (RKNs) belong to the genus *Meloidogyne*, which was proposed by Göldi in 1887^1,2^. These nematodes are recognized to be among the most damaging plant parasites, with estimated billions of USD of annual economic loss^1^. RKNs are obligatory endoparasites with an extensive host range^3^, where second stage juveniles (J2) penetrate plant roots and induce the formation of feeding sites in the plant vascular system and become sedentary. Infected plants show characteristic galls or root-knots in their root system^3^. Historically, molecular phylogenetic studies based on ribosomal DNA divided the genus into three major clades (I, II and III)^4^. This classification correlates with distinct reproductive strategies. As of today, around 100 species have been described^1,5^, distributed over eleven clades^6^.

Members of the genus display three main strategies for reproduction^7^. Most species described have dual reproductive modes, combining parthenogenesis with fusion of the products of meiosis restoring diploidy (automixis) and usually rare sexual reproduction (outcrossing and amphimixis). This first mode of reproduction is prevalent in RKN species of clades II and III (e.g. *M. hapla*, *M. chitwoodi*, *M. fallax*, *M. graminicola*, *M. naasi*, and *M. exigua).* Another frequent strategy is obligatory parthenogenesis, or fully asexual reproduction, with abnormal meiosis (abortive meiosis I) in which there is no pairing of homologous chromosomes, no reductional division and no fusion of the products of meiosis (apomixis). This is the case for most species in clade I^8^, which includes the most agriculturally damaging species^9^ (*M. incognita*, *M. luci*, *M. ethiopica*, *M. inornata, M. javanica*, *M. arenaria*, *M. enterolobii*). Finally, obligatory sexual reproduction (outcrossing and amphimixis) also occurs in some agronomically minor species such as *M. carolinensis*, *M. microtyla*, *M. megatyla*, *M. spartinae*, *M. kikuyensis*, *M. nataliei*, and *M. mali*^1^.

### Methods of identification

Accurate RKN species identification remains an essential aspect for appropriate resistant cultivar deployment and effective infestation management as different species have different host ranges, and different resistance genes control different RKN species^10^. This can also be employed in monitoring the spread and distribution of species^11^, which makes particular sense in the context of climate change. There are many established methods aimed at identifying different species, starting with the examination of morphological characters. For instance, the different perineal patterns as described by Chitwood in 1946^12^, where mature females are used to distinguish between different species. In addition to the requirement of a specialized taxonomic skillset, cases of intraspecific variation^10^ and misidentification between *M. incognita*, *M. enterolobii* and *M. inornata* have been reported when using this method^13^. Other morphological characters such as stylet and head shape have also been used to identify some *Meloidogyne* species^13^, but with various levels of success^1^.

Later, the North Carolina differential host test for species and “host races” identification was introduced by Hartmann and Sasser^14^. Differentiation between *M. incognita*, *M. javanica*, *M. arenaria* and *M. hapla* was observed based on reproduction capacity on different plant cultivars (cotton, peanuts, pepper, tobacco, tomato and watermelon). However, with more nematode species added and described, the North Carolina host test produced host reactions that overlap with no clear separation and is thus unreliable^10^.

Biochemical approaches for identification also exist, such as isozyme phenotyping, which is achieved by electrophoresis of protein extracts, followed by visualizing the activity of specific enzymes (e.g. esterase and malate dehydrogenase)^1^. This labor-intensive method is life stage dependent requiring egg laying females and with observed cases of intraspecific variation, or with different species yielding similar patterns ^1,10,13,15^.

Finally, DNA-based molecular markers, which do not rely on a particular life stage can help resolve the identification of morphologically or phenotypically similar species^16,17^. Markers such as Sequence Characterized Amplified regions (SCAR) are derived from Random Amplified Polymorphic DNA (RAPD), where species-specific Polymerase Chain Reaction (PCR) primers are used^1,18,19^. Using this method can result in false positives, such as the case of *M. graminicola* DNA amplification using a SCAR primer set initially thought to be specific to *M. naasi* ^20^, or false negatives, along with inconsistent and weak bands depending on the quality of DNA used^21^.

Many nuclear DNA sequences are also used for diagnostics such as the high copy number nuclear ribosomal RNA genes, internal transcribed spacers (ITS1, ITS2), which show some success in species identification but fall short for polyploid RKN species in clade I^1^. Mitochondrial DNA sequences have also been used for diagnostics, mainly the amplification of Cytochrome oxidase II (COX2) and 16S ribosomal RNA followed by restriction fragment length polymorphism (RFLP)^22^. However, some clade I species are reported to produce identical restriction patterns, or no digestion of the PCR product in some cases^22,23^. Cytochrome oxidase I (COX1) is also used and considered to be more discriminating between species than nuclear rRNAs genes^17^ however, it is not reliable for discriminating between clade I species (*M. javanica, M. incognita, M. arenaria, M. hispanica, M. floridensis*), with the exception of *M. enterolobii,* which is clearly distinct^1,24–26^. Finally, the mitochondrial NADH dehydrogenase subunit 5 (ND5) gene is also used and reported to differentiate between *M. incognita*, *M. javanica* and *M. arenaria*^25^. However, identical partial sequences are found among different species such as *M. hispanica*, *M. luci*, *M. ethiopica* and *M. incognita*^24^.

### Phylogeny and ploidy

Most molecular phylogenetic studies of RKN have been relying on nuclear markers, such as the 2002 study by De Ley *et al.* done on 12 *Meloidogyne* species which divided them into three distinct clades based on 18S ribosomal DNA sequences^4^. In the study, clade I comprised the obligatory parthenogenetic species *M. arenaria*, *M. javanica and M. incognita* as well as *M. floridensis*, a species whose reproductive mode remains unclear^27^. The remaining species studied were all facultative parthenogens, and distributed in clade II, which contained *M. hapla* and clade III which contained *M. exigua*, *M. graminicola* and *M. chitwoodi*. This classification is still used today, and the three major clades have been confirmed with later phylogenetic studies on the same gene^1,28^. However, the addition of more diverse species has led to the definition of more clades ^6^.

A complication is encountered when using nuclear sequences to resolve relationships between the closely related *Meloidogyne* species within clade I. These species most likely underwent interspecific hybridization events with similar unknown parents that led to polyploidy^29–34^. Because of that, these allopolyploid species possess multiple sub-genomes with various degrees of divergence between and within species. Consequently, most nuclear loci are present in multiple homoeologous copies with high divergence within a species. *M. incognita* is a triploid along with some *M. arenaria* lineages with designated AAB sub-genomes, while *M. javanica* and most *M. arenaria* lineages are tetraploid with designated AABB sub-genomes^32,33^. As a result, some sub-genomes are closely related between species (e.g. all the A’s or all the B’s) while there is a high divergence between A and B within the same species.

Therefore, identifying a standard single-copy nuclear marker for inferring phylogenetic relationships is challenging if not impossible. Even if a single copy gene is found, it was necessarily previously in 3 or 4 copies in these polyploid species and underwent losses. If the A and B copies are differentially and randomly lost between sister species, then the gene cannot be used as a phylogenetic marker in clade I RKNs. Hugall *et. al* in 1999, highlighted the presence of high heterogeneity of rDNA sequences in individuals belonging to clade I^30^. This was also shown by Tigano *et al.* in 2005, where several 18S rDNA sequences from the same species were not identical. Studies also showed discordance between phylogenies inferred from the mitochondrial COX2/16S region and 18S rDNA^28^.

Consequently, an important part of the RKN tree of life, which comprises the most economically important parasites, is still largely unresolved. This is not only a major limitation for accurate species identification but also for comparative genomics and the study of important trait evolution such as host range, ploidy level, or reproductive modes.

In this study, we assessed whether mitochondrial genomes had the potential to overcome the limitations of nuclear genomes towards resolving the phylogeny of root-knot nematodes, including the polyploid species. Therefore, we retrieved, assembled, and annotated the maternally inherited, non-recombining mitochondrial genome^35^ of several *Meloidogyne* species using data available in public databases. We used these data to reconstruct a mitogenome-based phylogeny of RKNs, covering 126 populations from 15 species. Then, we determined whether a subregion of the mitogenome would be suitable as a phylogenetically informative barcode for accurate species identification, based on phylogenetic placement on our RKN phylogeny. Accordingly, we propose a method for accurate identification of unknown RKN samples based on PCR of a mitochondrial barcode region followed by long-read sequencing and phylogenetic placement.

## Materials and Methods

### Mitochondrial and raw sequence data retrieval

We collected and extracted mitochondrial genome data for a total of 126 populations, covering 15 RKN species. Additionally, we included one outgroup species from the *Pratylenchus* genus, which is the closest to the *Meloidogyne* genus^36–38^.

We retrieved raw whole genome sequence data whenever they were available. Otherwise, the assembled mitogenomes were retrieved in FASTA format. The data was collected from the NCBI database.

**Table 1:** Data source of different species and respective populations included in this study (The asterisk refers to sequences suppressed from NCBI RefSeq)

| Species | Populations | Populations per study | BioProject/Accession | Associated publication |
|---|---|---|---|---|
| *Meloidogyne arenaria* | 9 | 1 | PRJEB61149 | Mota et al. 2024<sup>33</sup> |
|  |  | 2 | PRJNA784524 | Dai et al., 2023<sup>32</sup> |
|  |  | 3 | PRJNA340324 | Szitenberg et al. 2017<sup>31</sup> |
|  |  | 1 | PRJNA680876 | Unpublished |
|  |  | 1 | PRJNA438575 | Sato et al. 2018<sup>39</sup> |
|  |  | 1 | NC026554 | Humphreys-Pereira D.A et al. 2015<sup>40</sup> |
| *Meloidogyne chitwoodi* | 2 | 1 | PRJNA247658* | Humphreys-Pereira and Elling 2014<sup>41</sup> |
|  |  | 1 | PRJEB12397 | Unpublished |
| *Meloidogyne enterolobii* | 3 | 1 | PRJNA340324 | Szitenberg et al. 2017<sup>31</sup> |
|  |  | 1 | PRJEB69523 | Poullet et al. 2025<sup>42</sup> |
|  |  | 1 | NC026555 | Humphreys-Pereira and Elling 2015<sup>40</sup> |
| *Meloidogyne ethiopica* | 1 | 1 | PRJNA1501288 | Susič et al. 2026<sup>43</sup> |
| *Meloidogyne exigua* | 1 | 1 | MZ359281 | Thi Phan et al., 2021<sup>44</sup> |
| *Meloidogyne fallax* | 1 | 1 | PRJNA1173584 | Griffin et al. 2025<sup>45</sup> |
| *Meloidogyne floridensis* | 2 | 1 | PRJEB2953 | Lunt et al. 2014<sup>46</sup> |
|  |  | 1 | PRJNA340324 | Szitenberg et al. 2017<sup>31</sup> |
| *Meloidogyne graminicola* | 14 | 10 | PRJEB27567 | Besnard et al. 2019<sup>47</sup> |
|  |  | 1 | PRJNA252492* | Besnard et al. 2014<sup>48</sup> |
|  |  | 1 | NC056772 | Sun et al. 2014<sup>49</sup> |
|  |  | 1 | PRJNA411966 | Somvanshi et al. 2021<sup>50</sup> |
|  |  | 1 | PRJNA615787 | Thi Phan et al., 2020<sup>51</sup> |
| *Meloidogyne hapla* | 1 | 1 | PRJNA1265270 | Shakya et al. 2025<sup>52</sup> |
| *Meloidogyne hispanica* | 1 | 1 | PRJNA1225024 | Unpublished |
| *Meloidogyne incognita* | 74 | 1 | PRJEB61149 | Mota et al. 2024<sup>33</sup> |
|  |  | 47 | PRJDB9394 | Asamizu et al. 2020<sup>53</sup> |
|  |  | 8 | PRJNA340324 | Szitenberg et al. 2017<sup>31</sup> |
|  |  | 11 | PRJNA480412 | Koutsovoulos et al. 2020<sup>54</sup> |
|  |  | 1 | PRJNA784524 | Dai et al. 2023<sup>32</sup> |
|  |  | 1 | NC024097 | Humphreys-Pereira and Elling 2014<sup>41</sup> |
|  |  | 4 | PRJNA1026095 | Wasala et al. 2023<sup>55</sup> |
|  |  | 1 | PRJNA758215 | Collins et al. 2023<sup>56</sup> |
| *Meloidogyne inornata* | 1 | 1 | PRJNA1501288 | Susič et al. 2026<sup>43</sup> |
| *Meloidogyne javanica* | 9 | 1 | PRJEB61149 | Mota et al. 2024<sup>33</sup> |
|  |  | 1 | OR038715 | Unpublished |
|  |  | 1 | NC026556 | Humphreys-Pereira and Elling 2015<sup>40</sup> |
|  |  | 5 | PRJNA340324 | Szitenberg et al. 2017<sup>31</sup> |
|  |  | 1 | PRJNA784524 | Dai et al., 2023<sup>32</sup> |
| *Meloidogyne luci* | 5 | 1 | PRJEB27977 | Susič et al., 2020<sup>57</sup> |
|  |  | 4 | PRJNA1501288 | Susič et al. 2026<sup>43</sup> |
| *Meloidogyne oryzae* | 2 | 2 | PRJEB27567* | Besnard et al. 2019<sup>47</sup> |
| *Pratylenchus vulnus* | 1 | 1 | GQ332425 | Sultana et al., 2013<sup>58</sup> |
| Total | 127 |  |  |  |

**Table 2:** Mitogenome assembly size and GC% range for different species included. The ranges include de novo assemblies, RefSeq assemblies and mitogenomes obtained from NCBI.

| Species | Samples number | Assembly size range in bp | AT% Range |
|---|---|---|---|
| *M. arenaria* | 9 | 15,463-20,774 | 82.79-83.76 |
| *M. chitwoodi* | 2 | 18,201-20,424 | 84.4-84.79 |
| *M. enterolobii* | 3 | 17,053-22,017 | 82.99-83.25 |
| *M. ethiopica* | 1 | 17,021 | 83.47 |
| *M. exigua* | 1 | 20,974 | 87.01 |
| *M. fallax* | 1 | 20,049 | 85.28 |
| *M. floridensis* | 2 | 16,191-16,684 | 83.51-83.64 |
| *M. graminicola* | 14 | 16,967-20,030 | 83.51-84.28 |
| *M. hapla* | 1 | 17,558 | 81.69 |
| *M. hispanica* | 1 | 16,724 | 83.47 |
| *M. incognita* | 74 | 15,407-21,523 | 82.71-83.91 |
| *M. inornata* | 1 | 17,425 | 83.44 |
| *M. javanica* | 9 | 16,148-22,028 | 82.95-83.7 |
| *M. luci* | 5 | 15,563-22,003 | 83.41-83.74 |
| *M. oryzae* | 2 | 17,225-17,066 | 83.22-83.25 |
| *P. vulnus* | 1 | 21,656 | 75.14 |

Detailed information on each sample is available in (Supplementary Table 1).

### *M. arenaria* ploidy level estimation

Because both triploid and tetraploid populations of *M. arenaria* have been previously reported^32,33^, whenever highly accurate raw sequence data (min. Q20) was available, we used Smudgeplot v.0.4.0^59^ to estimate the corresponding nuclear genome ploidy level.

### Mitogenome assembly and annotation

For samples with available raw sequence data, we used three programs to assemble the mitogenomes, depending on the type of data.

NovoPlasty^60^ v.3.3, a software optimized for *de novo* organelle assembly from short-read whole genome sequencing data, was used for reads produced by Illumina and MGI (DNBSEQ) sequencers. A seed sequence of cytochrome oxidase I (COX1) gene belonging to *M. incognita* under the accession KM491188 was used to initiate the assembly for all short-read samples. The seed is used to retrieve matching reads which are then extended^60^.

ALADIN^61^ v.1.1, optimized for Nanopore and non-HiFi PacBio reads, was used for inputs produced by Nanopore or PacBio Sequel sequencers. The whole mitogenome of *M. incognita* population BZU6306 was used as a reference sequence to guide assemblies where minimap2^62,63^ v.2.26 is used to map long reads against the reference sequence and retrieve them. Subsequently, miniasm^63^ v.0.3 is used for assembly.

Finally, MitoHiFi^64^ v.3.3.1, optimized for PacBio High fidelity (HiFi) data, was used for two samples belonging to *M. hapla* population VW9 and *M. enterolobii* population E1834 whose sequence data was produced by Sequel II. The most closely related publicly available mitogenomes identified by MitoHiFI on the NCBI database as references were the complete mitogenome of *M. javanica* under the accession OR038715 and a *M. enterolobii* under the accession NC026555, respectively.

The assembled mitogenomes were queried against *M. incognita* RefSeq mitogenome under the accession NC024097 using BLAST in command line v 2.12.0 with default settings. This allowed to determine if the assembly is in the forward or reverse direction (5’ to 3’ or 3’ to 5’), which will later determine the direction of gene annotation. For assemblies that aligned in the reverse direction, reverse-complement sequences were produced using The Sequence Manipulation suite^65^ to facilitate downstream treatment of the data (Supplementary Table 1).

For mitogenomes obtained from Nanopore R9 flow cells and PacBio Sequel sequence data, that produce noisy long reads ^66^, a polishing step was done using Hapo-G^67^ v.1.3.6, a software that rectifies errors and inconsistencies in the assemblies by aligning high-quality sequence data to the assembly and making corrections based on coverage by these read data. This is particularly valuable for correcting mitogenomes assembled from long noisy reads for a more accurate downstream treatment. Polishing was done with short-read sequence data of the same sample when available; otherwise, the assembly was left unpolished. Polishing was also done for mitogenomes assembled with short-read sequence data. However, in this case the purpose was to remove ambiguous nucleotides, via a majority rule, rather than correct read errors to facilitate nucleotide translation at a downstream annotation step.

Mitogenomes were then annotated using GeSeq^68^ v.2.03, a webserver tool for organelle genomes annotation. For mitogenome annotations, the tool functions based on BLAT homology with reference annotations. References were selected based on the available RefSeqs for *Meloidogyne* in GeSeq’s local copy of NCBI RefSeq database, which are *M. arenaria* NC026554, *M. incognita* NC024097, *M. javanica* NC026556, *M. enterolobii* NC026555, *M. chitwoodi* NC024096* and *M. oryzae* NC041493* and *M. graminicola* NC024275*, where the last three cited references are suppressed on the current version of NCBI RefSeq 232. Thresholds of minimum 95% protein-coding gene and 90% rRNA sequence identities at the nucleotide level were applied, as well as a tRNA search.

*M. hapla* does not have a closely related reference for annotations available, therefore the attempt to annotate its mitogenome using the above-mentioned method was not successful. A second strategy to annotate its mitogenome was attempted using MitoS2^69^ v.2.1.7; designed for metazoan mitochondrial genome annotation. The software uses hidden Markov models (HMMs) based on amino acid sequences of protein coding genes (PCGs) in RefSeq 89 to guide the annotation process.

### Gene sequences Extraction, Translation and Alignment

The annotation results of PCGs, rRNAs, and tRNAs from GeSeq were produced in GFF3 format, which holds information on the coordinates of each of the annotated genes relative to the mitogenome assembly. To obtain the sequences in FASTA format, GFF3 files were converted into BED files with a custom bash script available on GitHub. This step was done to enable sequence extraction using BEDtools^70^ v.2.30.0.

Sequences for each protein-coding gene (ATP6, COX1, COX2, COX3, ND1, ND2, ND3, ND4, ND5, ND6, ND4L, and CYTB) and the two ribosomal RNAs (rrn16 and rrn12) were extracted using custom scripts from all the assembled mitogenomes and separated into multiFASTA files. The predicted tRNA sequences were not used in further downstream analysis due to their short length, resulting in a lack of robust nucleotide signal for tree reconstruction.

Sequences of PCGs were translated into amino acid sequences using genetic code table 5 (invertebrate mitochondrial). This step was done to determine the correct reading frame for the genes and was accomplished via the translate utility in biopython^71^ v.1.83 using a custom script.

MAFFT v.7.505^72,73^ (multiple alignments using fast Fourier transform) was then used on all the translated PCGs and rRNA FASTA files using the “auto” option to determine the best alignment strategy for each file. Translated and aligned PCGs sequences were then reverse translated back into nucleotide sequences using Pal2Nal v.14^74^. Pal2Nal constructs a codon-by-codon alignment from aligned protein sequences using original FASTA sequences as a guide. One alignment file is obtained per PCG/rRNA, and these files were then used as an input for phylogenetic tree reconstruction.

### Evolutionary Models and Gene-based Phylogenetic Reconstruction

IQ-Tree^75^ v.2.2.2.6, was used for phylogenetic reconstruction using Maximum Likelihood (ML) approach. ModelFinder^76^ integrated in IQ-Tree was used to identify the most appropriate evolutionary model for each of the twelve aligned and reverse translated PCGs and two aligned rRNAs (Supplementary Table 2). This step is essential for more accurate phylogenetic estimations^77^.

For each sample, the genes were concatenated using IQ-Tree to produce a concatenated partitioned model where each gene has its fittest evolutionary model associated. Ultra-fast bootstrap (set to 1000) and approximate likelihood ratio test (aLRT) were used to provide support values on tree branches and iTOL^78^ v.6.9 was used for tree visualization.

A second tree was constructed using the whole mitogenome sequence for *Meloidogyne* samples only (*P. vulnus* was excluded since the order of genes is different from RKN and therefore it cannot be aligned). The aim of this tree is to be used for phylogenetic placement using a potential barcode region described below. Mitogenomes were insured to have the same starting position using https://github.com/richarddurbin/rotate rotate^79^ and were anchored to start with COX2 gene. MAFFT was used to obtain multiple sequence alignment (MSA) followed by IQ-Tree for tree reconstruction under GTR+F+I+R4 evolutionary model.

### Identification of a potential barcode region

After reconstructing the phylogeny using the twelve PCGs and two rRNAs of the mitogenomes of *Meloidogyne* and *Pratylenchus*, the mitochondrial genic regions contributing the most to the phylogenetic signal were explored. The *Pratylenchus* sample used previously as an outgroup was removed from the data set as, at this step, only sites contributing to the discrimination between species within *Meloidogyne* genus were of interest. The phylogenetic tree without *P. vulnus* was reconstructed based on a concatenated MSA using the method mentioned previously. The alignment information output of IQTree^75^ v2.2.2.6, which reports the phylogenetically informative, uninformative and constant sites of the MSA was used to produce a density plot using a custom python script to identify the genes with the highest density of phylogenetically-informative sites. A 100bp sliding window was run across the MSA length (∼ 11 kb) where constant and uninformative sites were given an arbitrary value of 0 to represent absence of phylogenetic signal and informative sites were given a value of 1 (Fig. 3).

### Design of primers for barcode amplification

Using a ∼5 kb region containing the highest density of phylogenetically informative sites, we built a 60% consensus sequence from a MSA including 34 corresponding DNA sequences representative of the three main RKN clades. This consensus sequence was uploaded to the webtool Primer-Blast^80^. Ten candidate primer pairs were found. Web tool settings and results can be found in (Supplementary Tables 3, 4).

*In silico* polymerase chain reaction (PCR) was tested with each primer pair on all mitogenome assemblies collected or generated (126 assemblies) using OBITools^81^ v1.2.13, which is a set of software packages developed for DNA metabarcoding. More specifically, ecoPCR^82,83^ program was used to run *in silico* PCR. The software selects sequences from a database (the assembled RKN mitogenomes in this case) that match a given primer pair. A few parameters were adjusted before running ecoPCR: the minimum and maximum amplicon length were set to 4000 and 5500 bp respectively, 3 mismatches were allowed between the primer and target sequence. All sequences in the database were considered circular by the software.

Target sequences, where primers attached to a given mitochondrial assembly were retrieved to further investigate the number and location of mismatches per species (Supplementary Table 5). This information was used as a guide to design more optimized oligonucleotide primers for the pool of species of interest. The variations in primer sequences were tested for secondary structures between all possible sequences across all pairs using Multiple primer analyzer web tool by ThermoFisher. Sequences forming cross dimers and self-dimers were discarded, and the rest of the sequences were kept (Table 3).

**Table 3:**
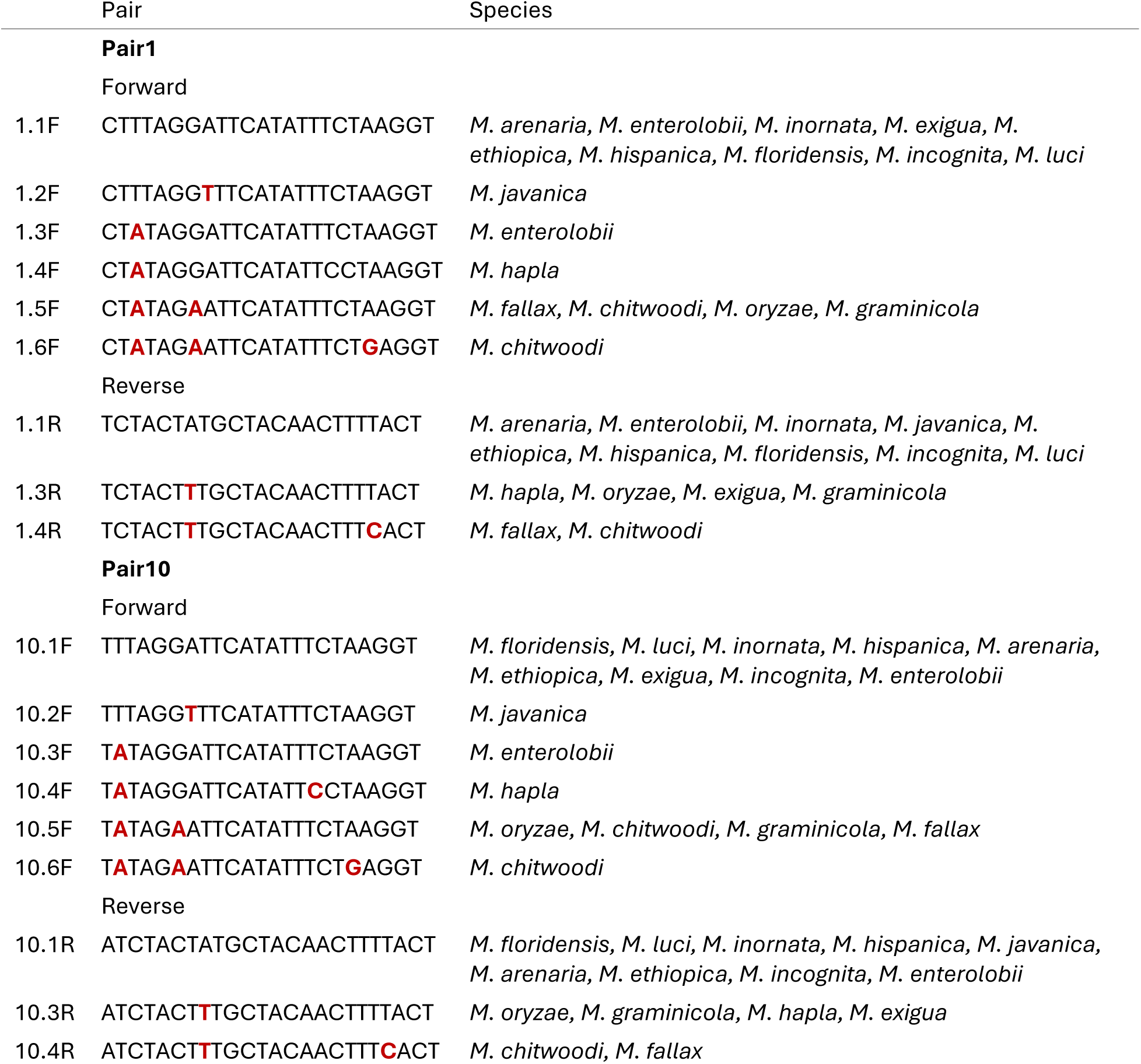
All designed oligonucleotide sequences and their corresponding species, with no expected cross- or self-dimer formation.

### Primer specificity testing

Primer specificity for *Meloidogyne* mitochondrial sequences was tested by downloading all available Nematoda mitochondrial sequences from NCBI. A total of 1,493 sequences were retrieved with some of them being partial mitochondrial sequences. An ecoPCR database was created with these sequences, and *In Silico* PCRs using primer pairs 1, 3 and 10 were run on this database, again using the parameters described above.

The primer pairs were also tested for complementarity against nuclear mitochondrial sequences (NUMTs) by blasting each primer sequence against WormBase ParaSite database. BLAST results for a pair of primers were compared to check if both forward and reverse primers have a match within the same contig (files and command lines are available here). Whenever this was the case, the complete contig sequence was taken and compared against NCBI database to verify if these contigs fully match complete mitochondrial contigs in size and sequence or with nuclear sequences.

### Wet lab validation

Genomic DNA was extracted from single second-stage juveniles of *M. arenaria*, *M. chitwoodi*, *M. enterolobii*, *M. fallax*, *M. hapla*, *M. incognita*, *M. javanica*, and *M. luci* using the KAWA buffer extraction method described by Holterman et al. (2012)^64^. Initial PCR assays were performed using primer pair 1 (1.1F, 5′-CTTTAGGATTCATATTTCTAAGGT-3′; 1.1R, 5′-TCTACTATGCTACAACTTTTACT-3′) and primer pair 10 (10.1F, 5′-TTTAGGATTCATATTTCTAAGGT-3′; 10.1R, 5′-ATCTACTATGCTACAACTTTTACT-3′). Based on the initial results, the modified primer pair 1.6F (5′-CTATAGAATTCATATTTCTGAGGT-3′) and 1.4R (5′-TCTACTTTGCTACAACTTTCACT-3′) was subsequently evaluated. Finally, primer pairs 1.1 and 1.6 were combined in a single long-range PCR assay. PCRs were performed using LongAmp® Taq 2× Master Mix (New England Biolabs) in a final reaction volume of 20 µl containing 10 µl LongAmp® Taq 2× Master Mix, 0.5 µl of each primer (10 µM), 1 µl DNA template, and nuclease-free water to a final volume of 20 µl. Single-primer-pair reactions contained one forward and one reverse primer, whereas combined-primer reactions contained primers 1.1F, 1.1R, 1.6F, and 1.4R. PCR amplifications were carried out in a SensoQuest Labcycler thermal cycler (SensoQuest, Göttingen, Germany) with an initial denaturation at 94 °C for 30 s, followed by 30 cycles of 94 °C for 15 s, a temperature ramp from 46 °C to 65 °C at 0.25 °C s⁻¹, 65 °C for 30 s, and an extension at 65 °C for 5 min. A final extension was performed at 65 °C for 10 min, followed by a hold at 10 °C. PCR products were separated on a 1% (w/v) agarose gel prepared in 1× TBE buffer and stained with ethidium bromide. Electrophoresis was performed in 1× TBE buffer using a 1 kb Plus DNA Ladder (New England Biolabs) as a molecular size standard. Amplification products were visualized under UV illumination.

### Amplicon phylogenetic placement

EPA-ng v0.3.8^84^ was used for phylogenetic placement of *In silico* produced amplicons on the phylogenetic tree reconstructed using the whole mitogenome sequence; with the tree alignment anchored at COX2 gene. For downstream treatment gappa v0.7.1^85^ was used to accumulate placement weights per query using EPA-ng output until the sum of likelihood weight ratios (LWRs) exceeds a threshold of 0.95. This is done to simplify the output by placing queries at more basal branches and reliably condense placements. Since the phylogenetic tree used for placements has multiple representatives belonging to the same species, LWRs of a query are split among the representatives for its corresponding species. A summary of the placement results can be found on Table 4, detailed gappa results and EPA-ng placement files are provided in (supplementary Table 6) and supplementary data.

**Table 4:** Gappa output showcasing the accumulated Likelihood weight ratio (with a 0.95 threshold) and the placement of each query sequence on the phylogenetic tree. LWR values here are the same for all primer 1 and 10 amplicons after accumulation with gappa thus represented with one column here.

| Query | Populations number | LWR | Placement on phylogenetic tree |
|---|---|---|---|
| *M. arenaria* | 9 | 1 | *M. arenaria* |
| *M. chitwoodi* | 2 | 1 | *M. chitwoodi* |
| *M. enterolobii* | 3 | 1 | *M. enterolobii* |
| *M. ethiopica* | 1 | 1 | *M. ethiopica* |
| *M. exigua* | 1 | 1 | *M.exigua* |
| *M. fallax* | 1 | 1 | *M. fallax* |
| *M. floridensis* | 2 | 1 | *M. floridensis* |
| *M. graminicola* | 14 | 0.9998-1 | *M. graminicola* |
| *M. hapla* | 1 | 1 | *M. hapla* |
| *M. hispanica* | 1 | 1 | *M. hispanica* |
| *M. incognita* | 73 | 0.9998-1 | *M. incognita* |
| *M. inornata* | 1 | 1 | *M. inornata* |
| *M. javanica* | 9 | 0.9998-1 | *M. javanica* |
| *M. luci* | 5 | 1 | *M.luci* |
| *M. oryzae* | 2 | 1 | *M. oryzae* |

## Results and discussion

### RKN mitogenomes are AT-rich and show conserved synteny

The *de novo* assembly sizes of all the mitogenomes (regardless of whether the input data consisted of long or short reads) ranged between 15,407 and 22,028 bp, which is within the expected range for nematodes (12 to 22 kb)^86^. All the assemblies were AT-rich (approximately 80%), which is also consistent with the mitogenome composition in Nematoda.

The 12 expected protein coding genes (PCGs), along with the two rRNAs genes and 22 tRNAs, were successfully predicted in the majority of species and populations (Fig. 1).

**Figure 1:**
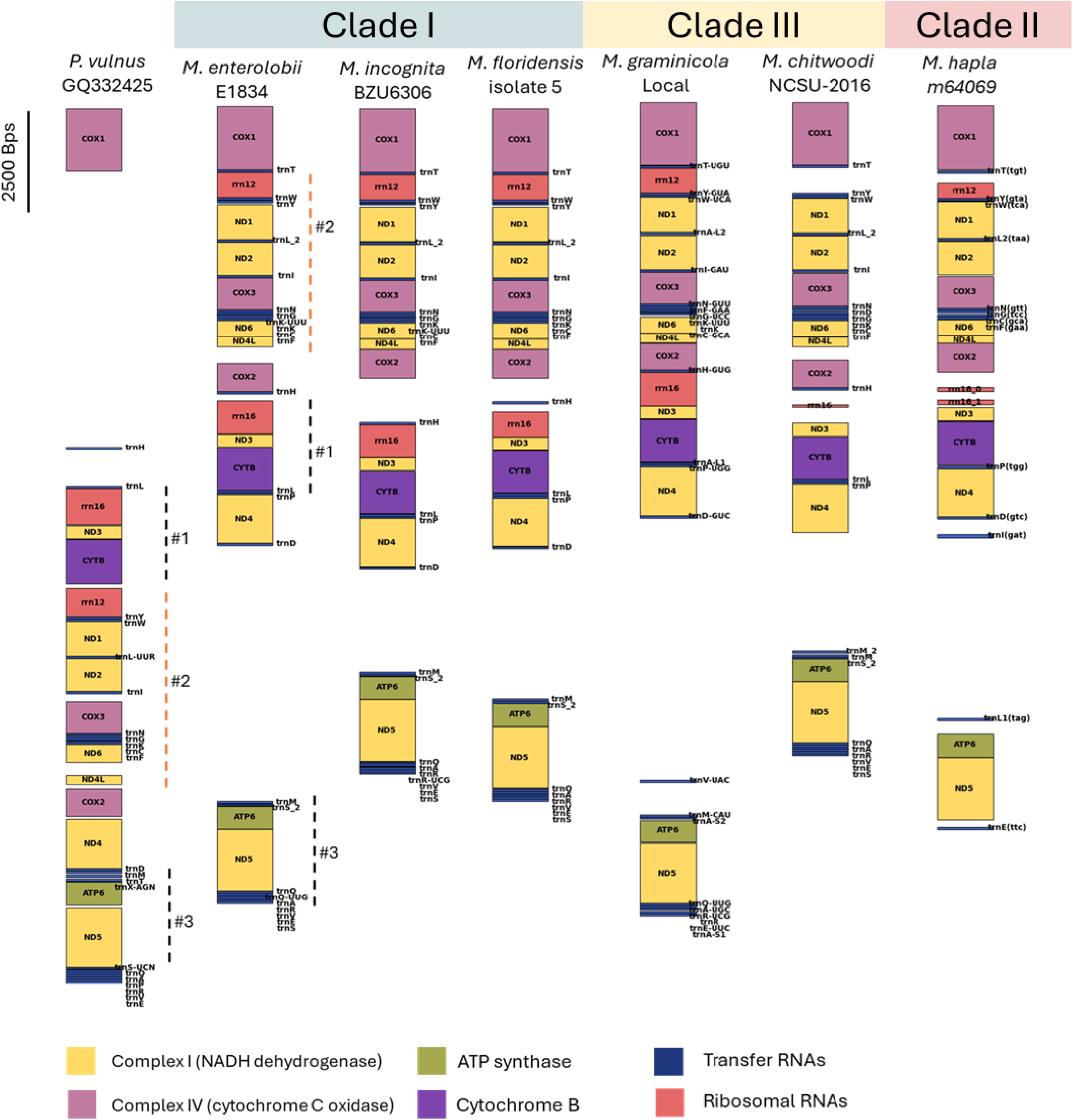
Gene order on the heavy strand of the mitogenome in representative Meloidogyne samples in comparison to P. vulnus. The size of the mitogenome is to scale starting with COX1 gene and ending with ND5 and a cluster of tRNAs in all species Empty spaces between COX1 and the final represented tRNA are noncoding intergenic regions. P. vulnus annotation is from NCBI, M. hapla annotation is from MitoS2 all other samples annotations are from GeSeq. Dashed lines numbered #1, #2, #3 represent blocks of synteny between P. vulnus and Meloidogyne species.

**Figure 2:**
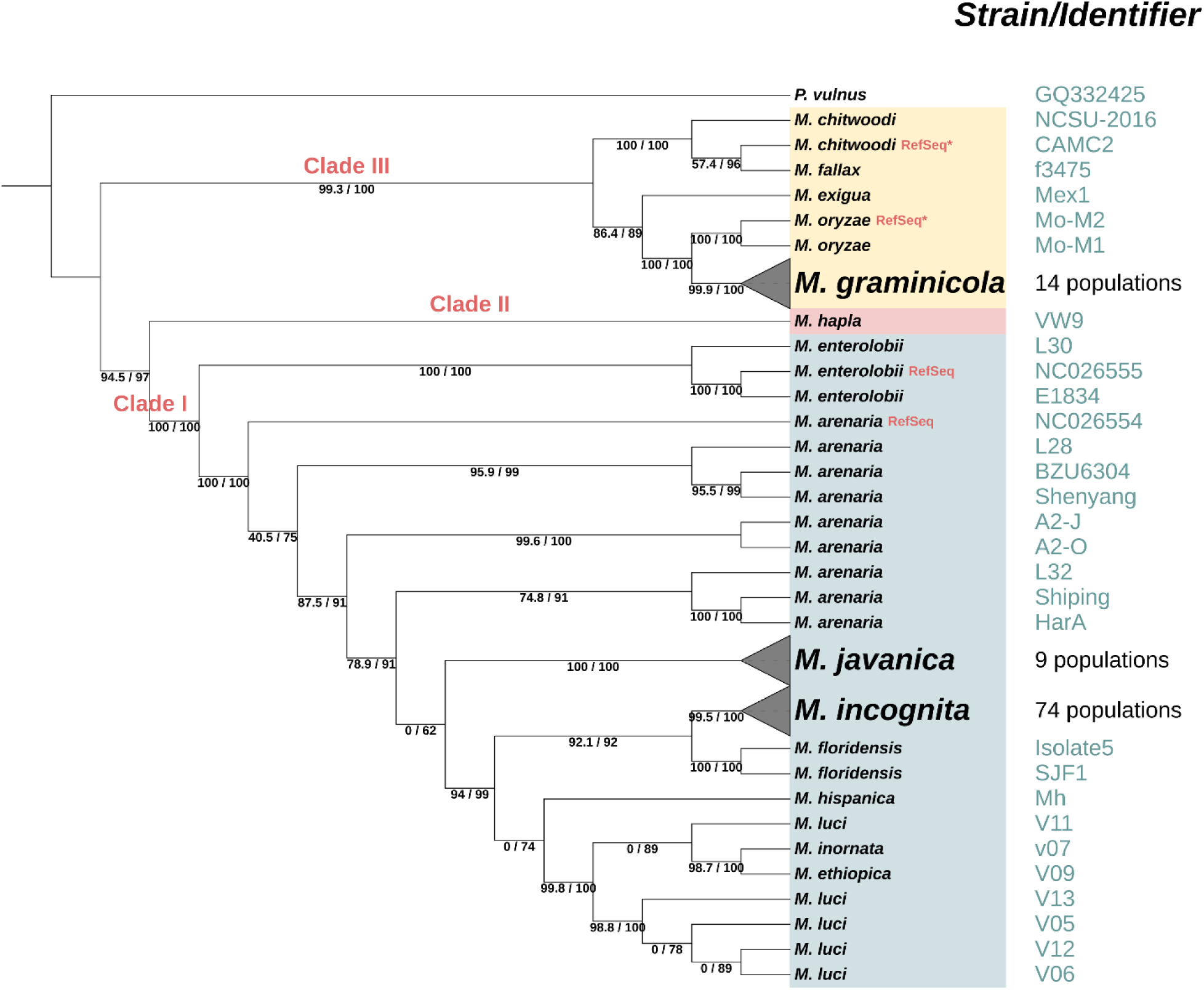
Maximum likelihood gene partition tree constructed using 12PCGs and 2 rRNA genes, obtained after reverse translation of aligned amino acid sequences. Support values displayed are (aLRT/UFBootstrap). The tree is rooted at midpoint and branch length is ignored for clarity. The strain of each sample is mentioned when available otherwise replaced by accession, clade with a large number of populations were collapsed and the number of populations is displayed instead of the strain

The relative order of PCGs is conserved among all the *Meloidogyne* species studied. However, there is a variation in the order of tRNAs and the number of non-coding regions (NCRs) between different species (Fig. 1; Supplementary Fig. 1). Within clade I, the order of PCGs, tRNAs and NCRs, as well as their number, is the same in *M. incognita*, *M. javanica*, *M. arenaria*, *M. hispanica*, *M. ethiopica*, *M. luci* and *M. inornata* (represented by one *M. incognita* sample in Fig. 1). When considering *M. floridensis* and *M. enterolobii* the PCGs and tRNA order is conserved but there is a higher number of NCRs compared to the above-mentioned species, with a 198 bp gap present between trnH and rRNA16 in *M. floridensis*. In *M. enterolobii*, a 166 bp gap is present along with a 404 bp gap between ND4L and COX2 not found in other members of clade I. With regard to clade III members, the PCGs order is conserved, however the tRNAs order is different from that observed in clade I, where in *M. graminicola* and *M. oryzae* there is a rearrangement in tRNA clustering (W-Y), (N-F-G-K(UUU)-K-C) as opposed to (Y-W), (N-G-K-K(UUU)-C-F) in clade I along with trnV being located in a non-coding region between ND4 and ATP6 and thus a higher number of NCRs. For *M. chitwoodi* we observe an insertion of trnD into a cluster (N-D-G-K-C-F) as opposed to clade I with (N-G-K-C-F) along with the presence of an extra NCR between ND4L and COX2 as seen in *M. enterolobii*. In clade II solely represented by *M. hapla* annotated via mitos2, the PCGs order appears to be conserved compared to other *Meloidogyne* species. However, with many of the tRNAs missing no reliable observations can be made regarding tRNA order along with the number of NCRs. This annotation shortcoming is further discussed below.

With respect to the outgroup *P. vulnus*, the mitochondrial PCGs order is not conserved relative to *Meloidogyne*; however, they have conserved syntenic blocks (Fig. 1). All the recorded genes in *Meloidogyne* and *Pratylenchus* are located on the same strand and transcribed in the same direction which is consistent with chromadorean nematode mitogenomes and unlike what we observe in enoplean nematodes and other animals where genes are found on both strands of the mitochondrial DNA^87,88^.

The annotation of *M. fallax* was partially complete with rRNAs missing while the 12 PCGs were all predicted. However, after the translation and reverse translation only fragments are obtained from the PCGs and this can be explained by the fact that the mitogenome assembly was produced using noisy ONT reads with no possibility for subsequent polishing, implying higher per-base error rate^66^. The same can be stated for the two *M. arenaria* Japanese populations (A2-J and A2-O) sequenced using PacBio RSII^89^. The annotation of *M. chitwoodi* (NCSU-2016) resulted in a successful prediction of the 12 PCGs but not the rRNAs. It should be noted that the annotation of this sample was obtained using *M. chitwoodi* NC024096, which was later suppressed from RefSeq. We hypothesize that with the availability of more reliable and curated references for this species, a complete annotation of rRNAs could be possible.

The annotation of the 16S rRNA in *M. ethiopica* (V09) and *M. inornata* (V07) was not obtainable; however, assuming conserved synteny and gene order, its predicted region in the mitogenome is vacant (Supplementary Fig. 1). Furthermore, a BLAST search using the *M. incognita* 16S rRNA on those mitogenome assembly returns a significant match on the full length with >80% identity. This ensemble of features suggests that failure of 16S rRNA annotation is an artifact of the method.

In the absence of a closely related mitogenome in RefSeq, *M. hapla* annotation could not be done with GeSeq. Annotation via MitoS2 software resulted in the prediction of 12 PCGs. However, the 12S rRNA was 367 bp, and 16S rRNA was annotated in two distant fragments of 97 and 108 bp, which is much shorter than what is recorded in the rest of *Meloidogyne* (∼ 600 bp and ∼ 800 bp respectively)^40,41,48,49^. Only 13 tRNAs were predicted out of the expected 22 (Fig. 1). MitoS2 was tested with 11 samples of different *Meloidogyne* species from our data pool, and there was a consistent result of incomplete tRNA and rRNA annotation. In contrast, a complete annotation was obtainable with GeSeq for the same 11 samples. This shortcoming might be explained by the presence of non-canonical start (TTA, TTT) and stop (T) codons in *Meloidogyne* mitogenomes ^40,41,48,49^ in reference to codon table 5 (Invertebrate mitochondrial), as well as truncated D and T arms in their tRNA^90^. Unlike GeSeq, MitoS2 seems to force PCGs to start and end with canonical start and stop codons. This results in the selection of the next available canonical codons, which can cause shifts in PCGs coordinates and overlap with tRNAs and rRNAs (Supplementary Table 7).

### Mitogenome-based phylogeny supports monophyly of most RKN species and suggests several *M. arenaria* mitotypes exist

The phylogenetic tree inferred from the partitioned concatenated matrix of the 12 PCGs and the two rRNAs provided a topology that confirmed the distribution of the 15 *Meloidogyne* species in three highly supported clades (I-III).

Clade I contains the polyploid and fully parthenogenetic species *M. enterolobii*, *M. arenaria*, *M. javanica*, *M. incognita*, *M. luci*, *M. inornata*, *M. ethiopica* and in addition to *M. floridensis,* whose ploidy level and reproductive modes are still unclear^27^. In our tree, *M. floridensis* (2 populations) is the closest relative of *M. incognita* (74 populations) and this phylogenetic relationship along with the separation of each species is highly supported with (99.5/100 alRT/UFBoot) and (100/100) confidence values respectively. This highlights the suitability of the sequences used to separate these two species but also puts them at an interesting position relative to each other, with previous studies of Lunt at al. (2014) and Szitenberg et al. (2017) suggesting that *M. floridensis* could possibly be a parental proxy of the hybrid triploid *M. incognita* (AAB subgenomes) ^31–33^.

Overall, species in clade I are well separated forming highly supported monophyletic groups except for *M. arenaria* and *M. luci.* This monophyly for members in clade I contrasts the failed resolution of relationships using nuclear markers.

*M. enterolobii* (previously known as *M. mayaguensis*) appears as a distinct lineage within clade I (as suggested by a longer branch in Supplementary Fig. 2), which supports previous findings on its independent origin from other clade I members^91,92^. This also confirms the results obtained by Szitenberg et al. (2017) based on a phylogeny of 533 orthology groups as well as mitochondrial phylogeny suggesting distinct evolutionary origin compared to other clade I members^31^. A recent analysis at the protein level yielded a phylogenetic tree placing

*M. enterolobii* as a distant relative of the rest of clade I RKN, providing yet another independent validation of its phylogenetic distance^91^. *M. arenaria* is not a monophyletic group in our tree and this result supports previous findings. Hyman and Powers (1991) hypothesized that *M. arenaria* is not a discrete genetic unit, but a hybrid lineage based on mitochondrial DNA genetic distance^93^. Hugall et al. (1994) showed that there is mitochondrial divergence between two lineages of *M. arenaria* as much as there is between either of these two lineages and *M. javanica* based on mitochondrial RFLP analysis. This divergence between lineages corresponded with isozyme phenotypes^94^. A 1994 study by Castagnone-Sereno et al. concerning phylogenetic relationships in RKN based on RAPD analysis showed that the clustering of *M. arenaria* populations as a monophyletic group had very poor confidence levels, also suggesting that it is not a discrete phylogenetic unit^95^. Later, a phylogeny deduced from RAPDs and AFLPs by Semblat and Castagnone-Sereno (2001) ^96^ further suggested that *M. arenaria* is a complex of lineages. Navas et al. (2001) demonstrated the same findings based on Multi locus Enzyme Electrophoresis (based on 7 enzymes)^97^. More recently, and with haplotype sequence analysis, Janssen et al. (2016) showed that, based on the sequences of 9 mitochondrial genes (16S rRNA, COX1, COX2, COX3, CYTB, ND1, ND2, ND3, ND5) of 80 *Meloidogyne* populations, *M. arenaria* is a non-monophyletic group. *M. arenaria* also showcased mismatches between isozyme and mitochondrial haplotypes where populations of different esterase phenotypes show identical mitochondrial haplotypes or vice versa, whereas *M. javanica* and *M. incognita* showed a consistent correlation between their esterase phenotypes and mitochondrial haplotypes^98^.

These findings are further supported by the cytogenetic diversity of *M. arenaria*, where the early works of Triantaphyllou (1985) showed extensive chromosomal diversity across 100 populations originating from 40 countries. He observed a triploid form (51-56 chromosomes in total), a hypotriploid form (40-48 chromosomes), as well as a diploid form (30-38 chromosomes), with the triploid form being the most common among the three^99^. More recently, Dai et al. (2023) identified two distinct lineages of *M. arenaria:* a triploid and a tetraploid lineage based on k-mer frequency and genome assembly analysis^32^. Interestingly, these two lineages belonged to two distinct phylogenetic groups and branches in the mitochondrial-based phylogeny done by the authors. Both lineages are included in our phylogeny (Shiping and Shenyang strains) and also belong to two distinct branches. Mota et al. (2024) showed tetraploidy of a *M. arenaria* strain BZU6304 which is also included in our phylogeny based on k-mer frequency analysis and by calculating average copy number of core eukaryotic genes (∼3.8 copies)^33^. The two known tetraploid *M. arenaria* populations cluster together in our tree with high support values (95.5/99). However, based on k-mer analysis (Supplementary Fig. 3) there seems to be no correlation between predicted *M. arenaria* ploidy levels and monophyletic groups.

The 9 populations of *M. javanica* formed a highly supported monophyletic group (100/100). However, the sister position of this monophyletic group to the group containing *M. incognita*, *M. floridensis*, *M. luci*, *M. ethiopica*, *M. inornata* and *M. hispanica* is not highly supported (0/62).

*M. hispanica,* represented by one sample, appears in a sister position relative to other members of what has been named the *M. ethiopica* group (MEG)^100^, but this is not strongly supported and thus remains uncertain (0/74). In contrast, *M. inornata*, *M. ethiopica* and *M. luci* form a single highly supported monophyletic group (99.8/100), confirming the close relatedness of these three species. When looking at each species individually 4 out of the 5 populations of *M. luci* cluster together with very high support values (98.8/100). However, the 5^th^ population (V11, from Guatemala) seems to cluster with *M. inornata* and *M. ethiopica* albeit with low support values (0/89). It is worth noting that in the 2016 study by Janssen et al. where three *M. luci* populations from Slovenia, Guatemala and Iran were included, it was found that isolates from Slovenia and Iran shared the same mitochondrial haplotype. However, the isolate from Guatemala was placed in a paraphyletic position^98^. It is well established in the literature that these three sister species *M. inornata*, *M. ethiopica* and *M. luci* (MEG) are difficult to distinguish, either based on morphology, or the mitochondrial DNA region spanning COX2-16S rRNA gene or esterase isozyme profiles ^100–102^. Our methodology seems promising in separating them however, a larger sample pool should be explored to definitely conclude on this group.

In our result, clade III contains the facultative parthenogenetic species *M. chitwoodi, M. fallax, M. exigua,* and *M. graminicola,* as well as *M. oryzae,* described as an obligatory parthenogen. Two well supported main subclades appear in that clade, one containing *M. chitwoodi* and *M. fallax,* and one containing *M. exigua*, *M. oryzae* and *M. graminicola.* In the first subclade*, M. chitwoodi* does not appear to be monophyletic, as one sample is grouped with *M. fallax* (57.4/96). However, this result can be explained by the incomplete annotation of rRNAs of *M. fallax* as well as the truncation of most of its PCGs after the translation step. In the other subclade, all the species formed highly supported monophyletic groups. This division of clade III is also reported in phylogenies constructed based on concatenated 18S rRNA, ITS, D2D3 of 28S, COX1 and COX2 genes by Mondal et al. (2024)^103^

The placement of *M. oryzae* in clade III is contradictory to the result obtained by Álvarez-Ortega et al. (2019) where it was placed in clade I, using the nuclear marker ITS1 - rRNA gene for *M. oryzae* retrieved from the following accession KY962654. This accession belongs to *M. oryzae* Mo2 isolate from Santa Catarina/Brazil submitted by Mattos et al. (2018)^104^. The same *M. oryzae* sample (3n = 50-56) clustered with clade I obligatory mitotic species based on ITS1–5.8S–ITS2 rRNA Neighbor-joining phylogeny^104^. Ortega argues that previous placements in the literature of *M. oryzae* in clade III based on COX1 is due to cases of misidentification of *M. oryzae* as *M. graminicola* or another unknown species^6^.

However, our mitochondrial phylogeny confirms that the two *M. oryzae* populations used in our study, which were collected from French Guiana (Mo-M1) and Surinam (Mo-M2)^47^, belong to clade III as a sister species to *M*. *graminicola*. The placement of *M. oryzae* in clade III is supported by phylogenetic studies based on 18S rDNA sequences as well as mitochondrial sequences^7,28,47,105^. This is further supported by shared morphological characteristics and host range between *M. oryzae* and *M. graminicola*^28,106^.

### A barcode region and primer pairs for RKN species identification

The concatenated length of all the gene partitions in the MSA used to reconstruct the phylogeny of *Meloidogyne* alone is 11,546 sites. Out of these, 4,266 are phylogenetically informative, 1,053 are uninformative, and 6,226 are constant. By plotting these sites along the MSA, we can see peaks in the density of informative genes in ATP6, ND5 and the 12S rRNA (Fig. 3).

**Figure 3:**
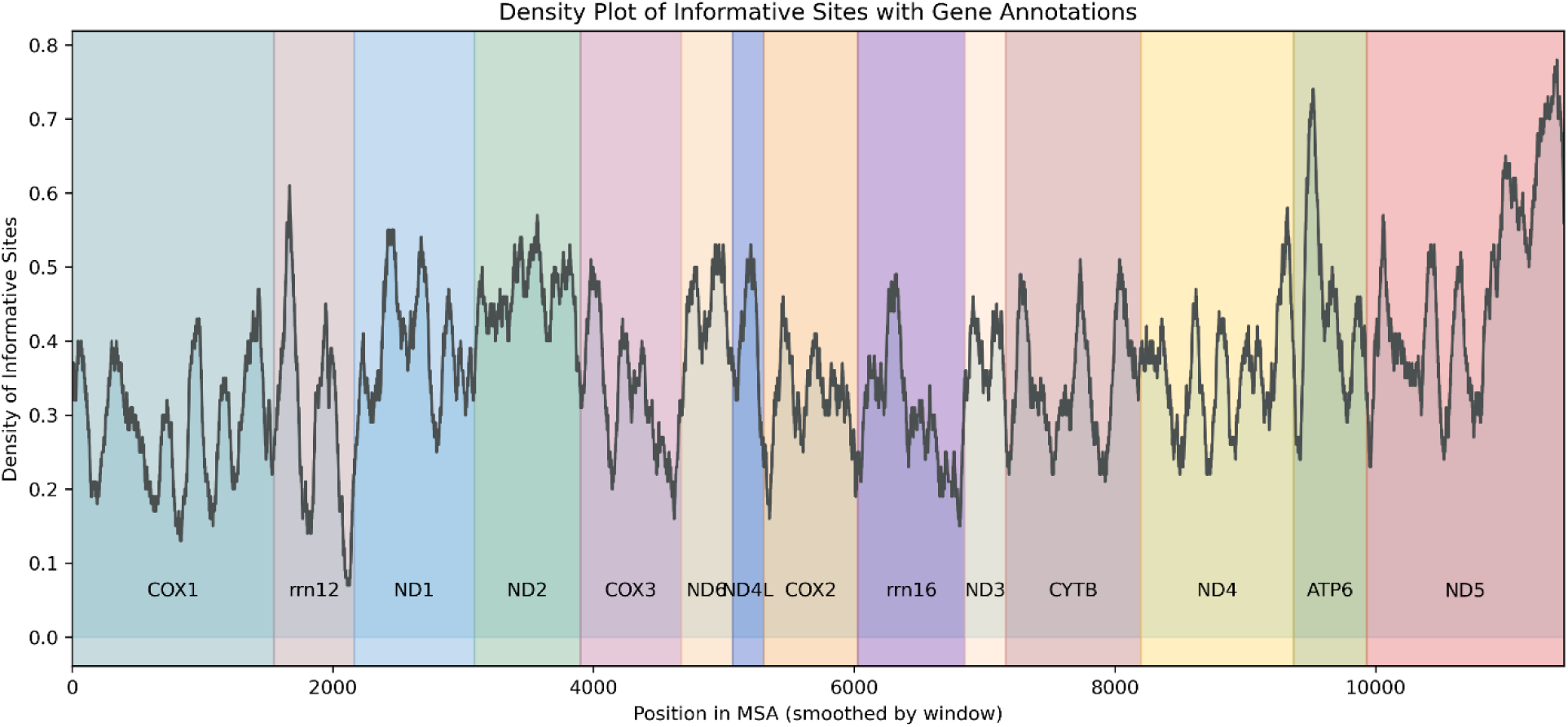
Density plot produced with the multiple sequence alignment of the partitioned phylogenetic tree and IQ-tree output of phylogenetically informative sites (for 12 PCGS and 2 rRNAs genes) A sliding window of 100 bp was used across the alignment to calculate the density of informative sites

The concentration of informative sites in ND5 gene is in accordance with the finding of Janssen et al. (2016)^98^ where ND5 contained the largest number of variable positions and was the most effective single gene for distinguishing the major *Meloidogyne* lineages. However, on its own ND5 is not sufficient to distinguish different species specifically in clade I (Supplementary document 2). Due to the position of these three candidate genes in the mitogenome and with COX1 positioned between ND5 and 12S rRNA gene (Fig. 4), the entire ∼5 kb region spanning ATP6-rrn12 was considered as a candidate for RKN barcode development and thus for primer design.

**Figure 4:**
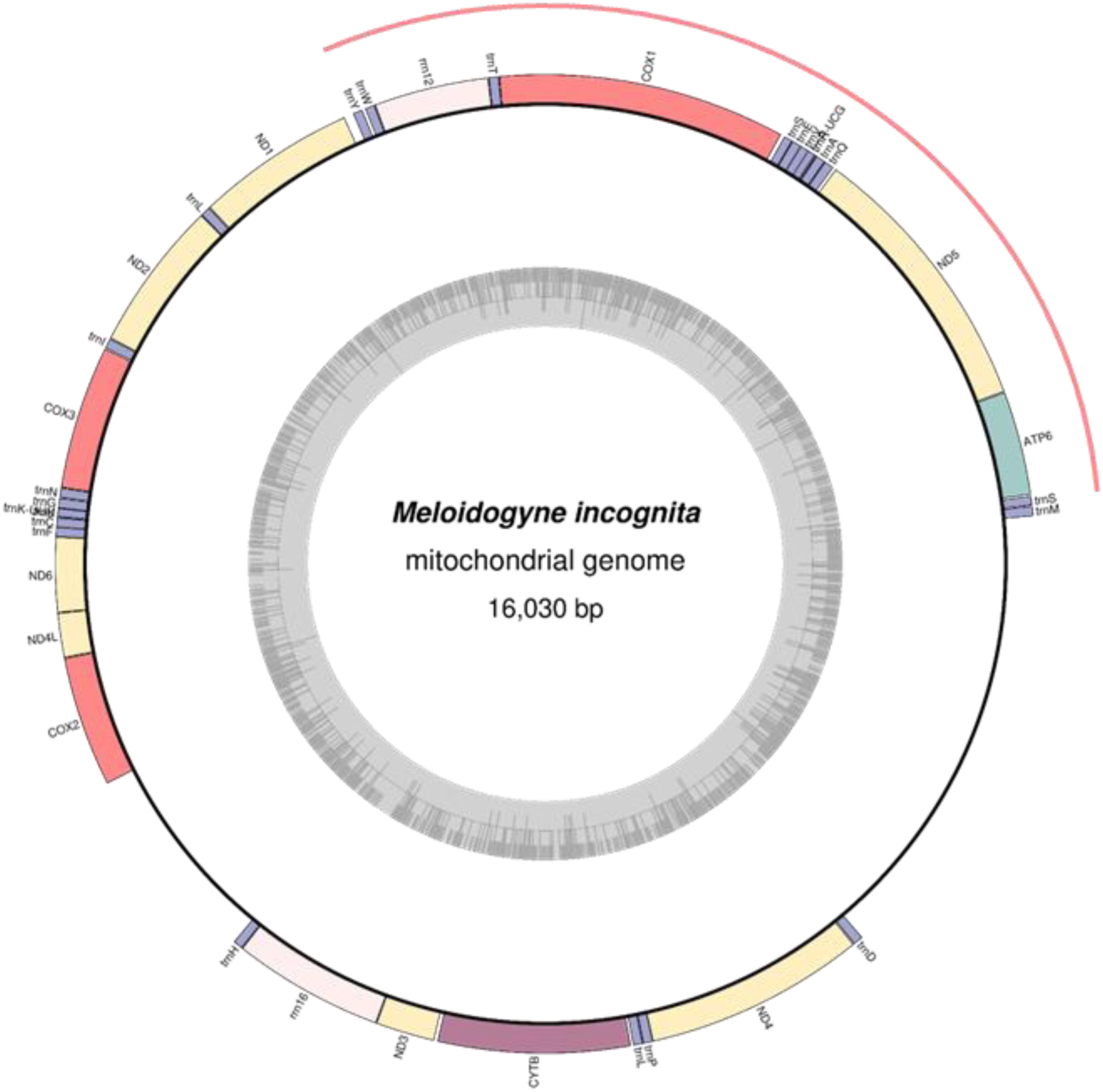
Circular representation of Meloidogyne incognita (strain BZU6306), with the ∼5 kb candidate barcode region indicated.

Three out of the ten primer pairs (1, 3 and 10) tested for *In Silico* amplicon production yielded amplicons for all included *Meloidogyne* samples within the expected size range (4000-5500 bp). Primer pair 3 was discarded due to substantial cross dimer formation based on Multiple Primer Analyzer results (Supplementary table 5). Only pairs 1 and 10 were kept. Oligonucleotides were designed for these two pairs to accommodate target site variation between different species as shown in Table 3.

For wet-lab validation, the representative primer variants 1.1F/1.1R and 10.1F/10.1R were initially tested on *M. incognita* and *M. enterolobii*. Both primer pairs successfully amplified a single fragment of the expected size (∼5 kb). The two primer pairs were subsequently evaluated on *M. arenaria*, *M. chitwoodi*, *M. enterolobii*, *M. fallax*, *M. hapla*, *M. incognita*, *M. javanica*, and *M. luci*. Both primer pairs successfully amplified the expected ∼5 kb fragment from all tested species except *M. chitwoodi* (Fig. 5, Supplementary Fig. 4). As both primer pairs showed the same amplification pattern, primer pair 1 was selected for further optimization.

**Figure 5.**
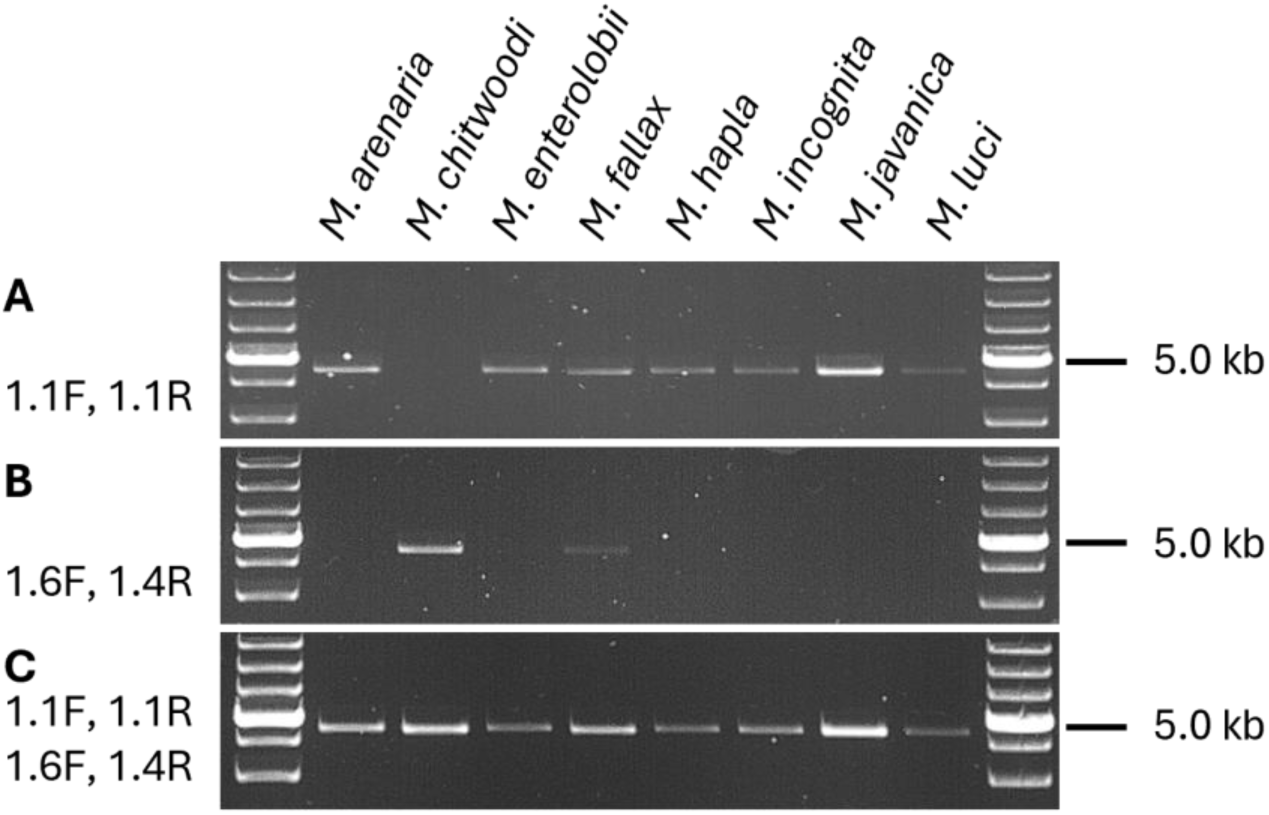
Wet-lab validation of the long-range PCR assay using DNA from M. arenaria, M. chitwoodi, M. enterolobii, M. fallax, M. hapla, M. incognita, M. javanica, and M. luci (left to right). (A) Amplification using primer pair 1.1F/1.1R produced the expected ∼5 kb fragment for all tested species except M. chitwoodi. (B) Amplification using the modified primer pair 1.6F/1.4R produced the expected ∼5 kb fragment for M. chitwoodi. A faint amplification product was observed for M. fallax. (C) Long-range PCR using the combined primer pairs 1.1F/1.1R and 1.6F/1.4R produced the expected ∼5 kb fragment for all tested Meloidogyne species. A 1 kb Plus DNA Ladder (New England Biolabs) was used as molecular size standard.

To improve amplification of *M. chitwoodi*, primer variant 1.6F was combined with primer 1.4R based on sequence differences identified at the primer binding sites for *M. chitwoodi* (Table 3). This modified primer pair successfully amplified the expected ∼5 kb fragment from *M. chitwoodi* and produced a faint amplification product for *M. fallax*, while no amplification was observed for the remaining tested *Meloidogyne* species (Fig. 5B).

Finally, primer pairs 1.1F/1.1R and 1.6F/1.4R were combined in a single long-range PCR assay. The combined primer pairs successfully amplified the expected ∼5 kb fragment from all eight tested *Meloidogyne* species, including *M. chitwoodi* (Fig. 5C). These results demonstrate that primer pair 1.1 provides broad amplification across the majority of the *Meloidogyne* species evaluated, whereas the modified primer pair 1.6F/1.4R complements this assay by enabling amplification of *M. chitwoodi*. Together, the two primer pairs provided complete amplification of all *Meloidogyne* species tested. Furthermore, the PCR validation supported the *in silico* predictions, highlighting the value of the bioinformatic workflow for primer design and optimization. This approach provides a flexible framework for refining existing primers and designing new primer variants as additional *Meloidogyne* mitochondrial genomes become available.

### Phylogenetic placement of virtual amplicons allows accurate species identification

The ∼5 kb mitochondrial region we selected as a marker encompassed only a subset of the 12 PCGs and one of the two rRNA genes present in the concatenated MSA. Furthermore, this barcode region also encompasses interspersed tRNA genes not represented in the concatenated MSA. Therefore, the barcode region cannot be directly aligned continuously to the concatenated MSA. Consequently, for phylogenetic placement, we used the whole mitogenome MSA and tree which is necessarily associated to a single evolutionary model ‘averaged’ on the dataset but yet produces a similar tree topology.

The phylogeny reconstructed with the whole mitogenome (Fig. 6) recapitulates what was observed in the tree reconstructed using the 12 concatenated PCGs and 2 rRNAs (Fig. 2) with few changes in the topology as well as support values. For instance, *M. fallax* and *M. chitwoodi* are now well separated here with a high support value (100/100) as opposed to what we observe in the partitioned genes tree where the two species formed a monophyletic group with (57.4/96) support values. This confirms our hypothesis that the downstream translation and reverse translation steps for the PCGs in *M. fallax, resulting* in only small gene fragments substantially perturbs phylogenetic reconstruction based on PCGs. We would expect to obtain a better separation of these species under a partitioned model with the availability of high-quality short read data for polishing *M. fallax* assembly produced using noisy R9 ONT data.

**Figure 6:**
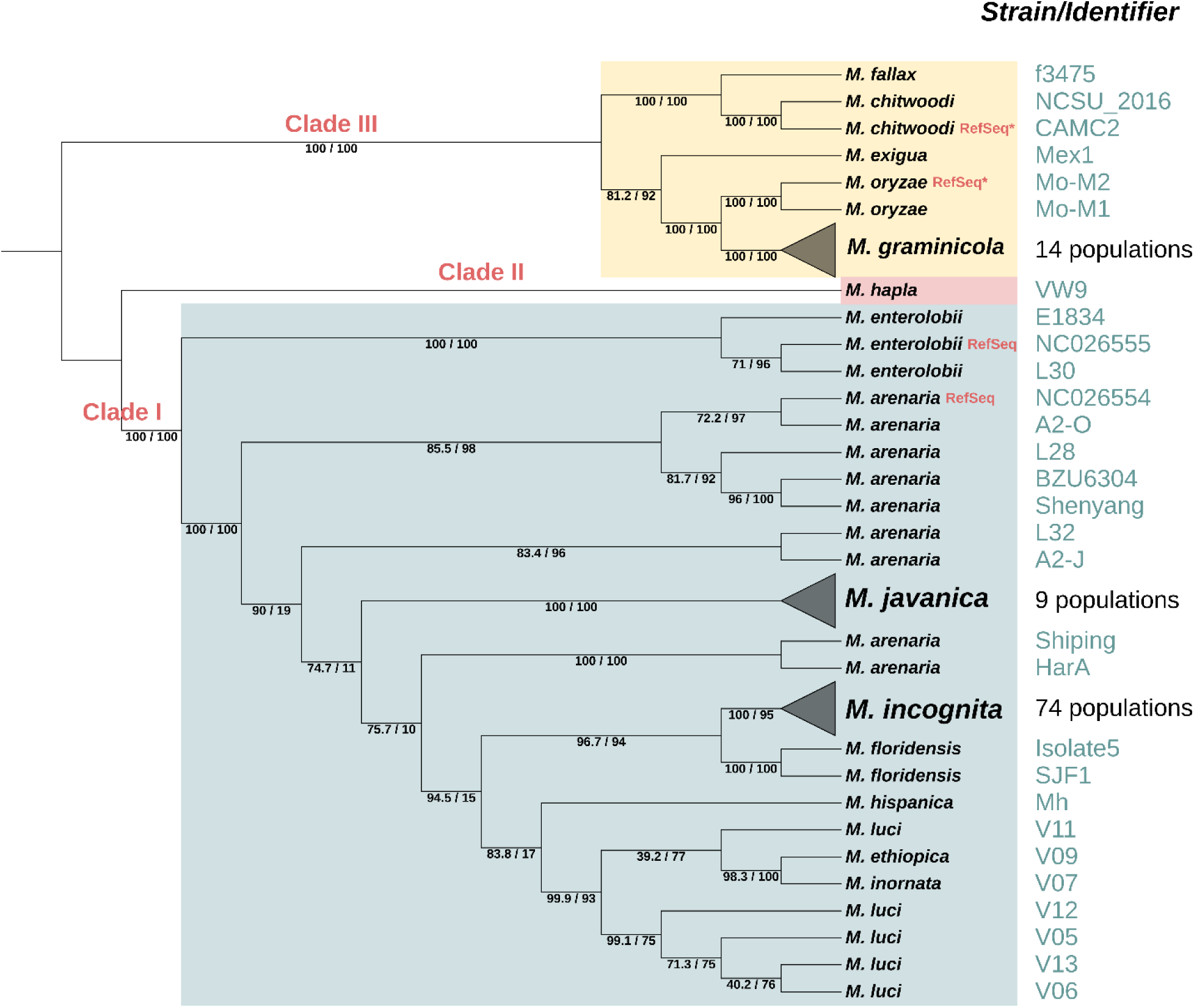
Maximum likelihood whole mitogenome tree. Support values displayed are (aLRT/UFBootstrap). The tree is rooted at midpoint and branch length is ignored for clarity. The strain of each sample is mentioned when available otherwise replaced by accession, clades with a large number of populations were collapsed and the number of populations is displayed instead of the strain.

Another difference here is that the position of the monophyletic group containing *M. arenaria* (Shiping and HarA) strains appears to be closer to *M. incognita*, *M. floridensis* and what is referred to as MEG, as opposed to what we observe in the partitioned gene tree in (Fig. 2). However, this position is weakly supported (74.7/11), thus no conclusions can be drawn regarding the relative positions of *M. javanica*, *M. araneria* and the above-mentioned species. This observation is true for both the partitioned genes tree and the whole mitogenome tree due to low support values in both cases.

In the partitioned phylogenetic reconstruction (Fig. 2), *M. arenaria* strain L23 grouped with strains Shiping and HarA with moderate to high support (74.8/91). However, in the unpartitioned whole mitogenome tree (Fig. 6) we observe a topological discordance with L23 shifting to group with the Japanese strain A2-J (83.4/96). This discrepancy can be attributed to sequence quality issues with Japanese samples being assembled using PacBio RSII with uncorrected errors resulting in truncated genes used in the partitioned tree.

Overall, the partitioned tree can be assumed to be more robust, due to concatenated independent fittest evolutionary models being selected for each individual gene. However, this methodology is inherently vulnerable and dependent on the quality and completeness of gene prediction.

For all the 15 different *Meloidogyne* species, the phylogenetic placement on the whole mitogenome tree of virtual ∼5 kb amplicons obtained with *in silico* PCR resulted in correct placement. Therefore, we propose this region as a potential convenient barcode sequence for reliable identification of unknown *Meloidogyne* samples, including in clade I, which was previously difficult to resolve due to the polyploid hybrid genomes.

## Conclusion

Accurate identification of *Meloidogyne* species is crucial for the implementation of suitable management strategies, such as crop rotation or deployment of resistant cultivars. It is equally important in research settings to ensure the correct identification of species of interest and thereby ensuring the validity of following scientific findings, for instance to study the evolution and transition of traits, phenotypes and characters. Species delimitation in *Meloidogyne,* particularly among members of clade I, remains difficult with current methods of identification and their resolution due to morphological similarities, ambiguous or weak bands with isozyme analysis, and limited resolution of single locus DNA markers.

This study highlights the potential of using *Meloidogyne* mitogenomes to reconstruct a maternal phylogeny that can confidently delimit different species in the genus, bypassing the complications that nuclear polyploidy and hybridization poses when inferring phylogenies using nuclear markers. Based on our findings, we propose a new mitochondrial barcode region spanning from ATP6 to 12S rRNA gene (∼ 5 kb) as a marker region for species identification. This region provides the resolution necessary to reliably place *Meloidogyne* samples on a backbone mitochondrial phylogenetic tree, associated with a confidence score based on our *in silico* species placements results. Moreover, primers designed in this study were successfully used to amplify this ∼5 kb region. A final step would be to sequence the amplicons obtained following by phylogenetic placement.

While this methodology represents a promising and sensitive diagnostic tool, the paraphyly and intraspecific variability in species like *M. arenaria* and *M. luci* emphasizes the evolutionary complexity of this genus and serves as an invitation to re-evaluate species boundaries, not only based on mitochondrial phylogeny results but also combined with morphological and nuclear genetic evidence. Expanding taxonomic and geographic sampling particularly for underrepresented species (given that 74 out of 126 populations analyzed belonged to *M. incognita*) could help in drawing stronger conclusions for species like *M. arenaria* and *M. luci*.

## Data availability

Mitogenomes assembled in this study are available on the French national data repository ‘Recherche Data Gouv’ at the following address: https://entrepot.recherche.data.gouv.fr/dataverse/MitoRKN/ under folder name Mitogenomes_cleaned. Input data for reconstructing the mitogenome phylogeny via a partitioned concatenated model are available under IQ_tree_input_concat_run2, Input data under IQ_tree_input_density_plot_run4 contains the same data as in the previous folder excluding *Pratylenchus vulnus* sample and was used to produce the density plot in our results. IQ_tree_input_whole_mitogenome contains input data for reconstructing the whole mitogenome tree used as a backbone tree for phylogenetic placements. Genes_not_translated folder contains untranslated, unaligned mitochondrial gene sequences.

## Code availability

Custom scripts used in this study are available in the following GitHub repository: https://github.com/melworm/Mitogenome-phylogenomics

## Acknowledgements

Many thanks to the genotoul bioinformatics platform Toulouse Occitanie (Bioinfo Genotoul, https://doi.org/10.15454/1.5572369328961167E12) as well as the bioinformatics and genomics platform, BIG, Sophia Antipolis (ISC PlantBIOs, https://doi.org/10.15454/qyey-ar89) for storage and computing resources. We would also like to thank Cyril Van Ghelder, Dominique Colinet, Georgios Koutsovoulos, Julia Truch and Marc Bailly-Bechet for discussions and advice that helped push this project forward. Our thanks also extend to Saša Širca for producing and providing early access to raw sequence data for *Meloidogyne ethiopica, Meloidogyne inornata* and *Meloidogyne luci* samples.

