## Supplementary figures for "*Meloidogyne* Mitochondrial Phylogeny: Establishing a New Species Identification Strategy for Root-Knot Nematodes"

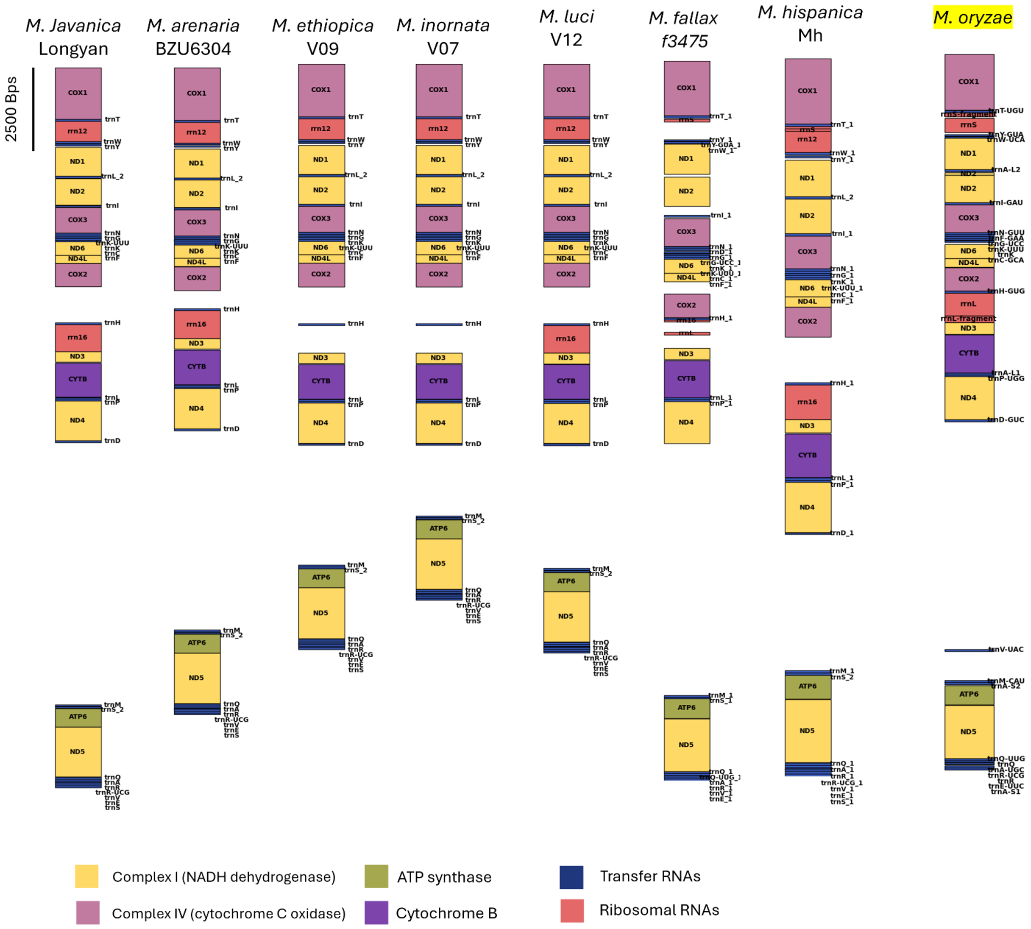


**Supplementary Figure 1**: Gene order on the heavy strand of the mitogenome in representative *Meloidogyne* samples.
The size of the mitogenome is to scale starting with COX1 gene and ending with ND5 and a cluster of tRNAs in all species.
Empty spaces between COX1 and the final represented tRNA are noncoding intergenic regions.

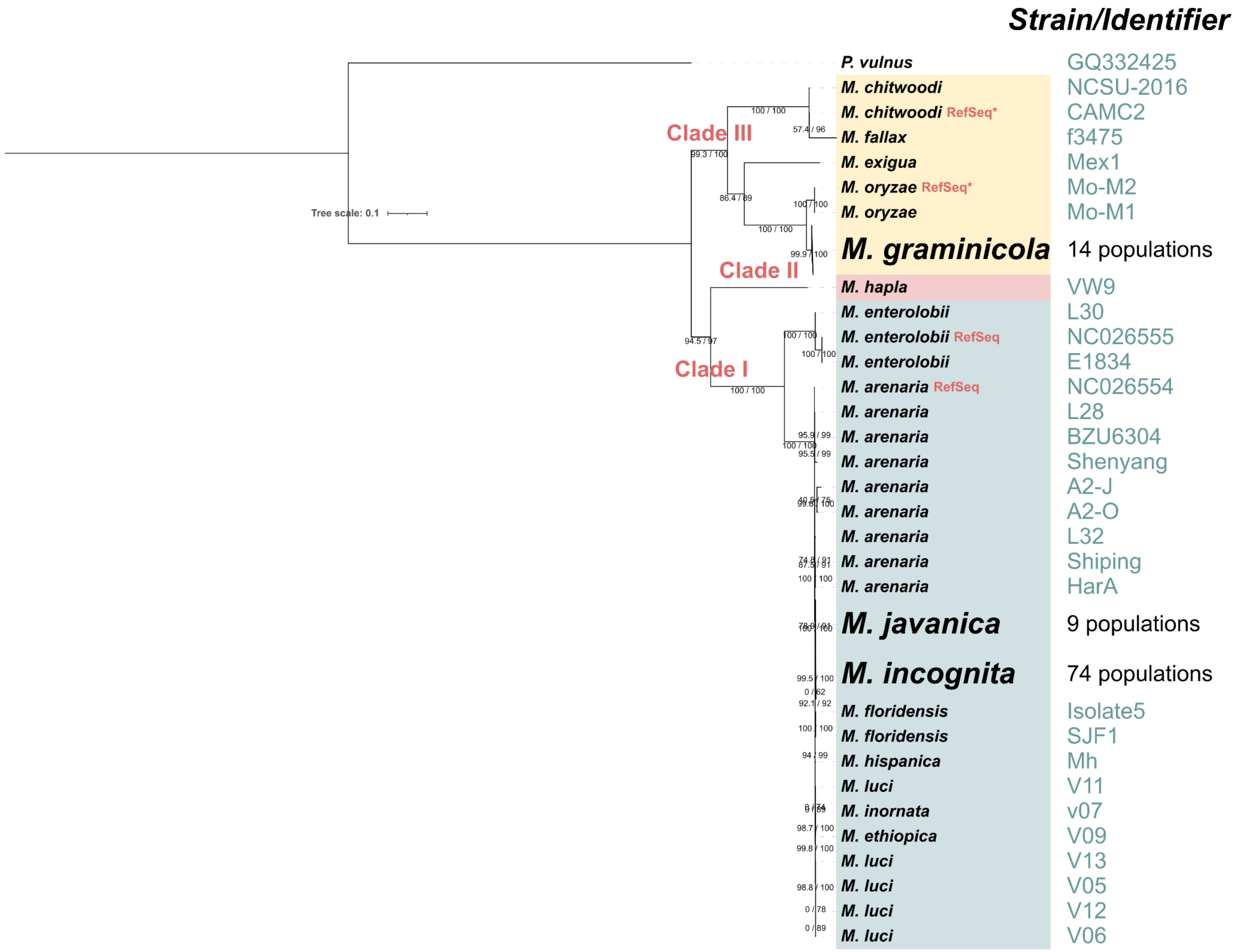


**Supplementary Figure 2:** Maximum likelihood gene partition tree constructed using 12PCGs and 2 rRNA genes, obtained after reverse translation of aligned amino acid sequences. Support values displayed are (aLRT/UFBootstrap).
The tree is rooted at midpoint with branch length displayed.
The strain of each sample is mentioned when available otherwise replaced by accession, clade with a large number of populations were collapsed and the number of populations is displayed instead of the strain

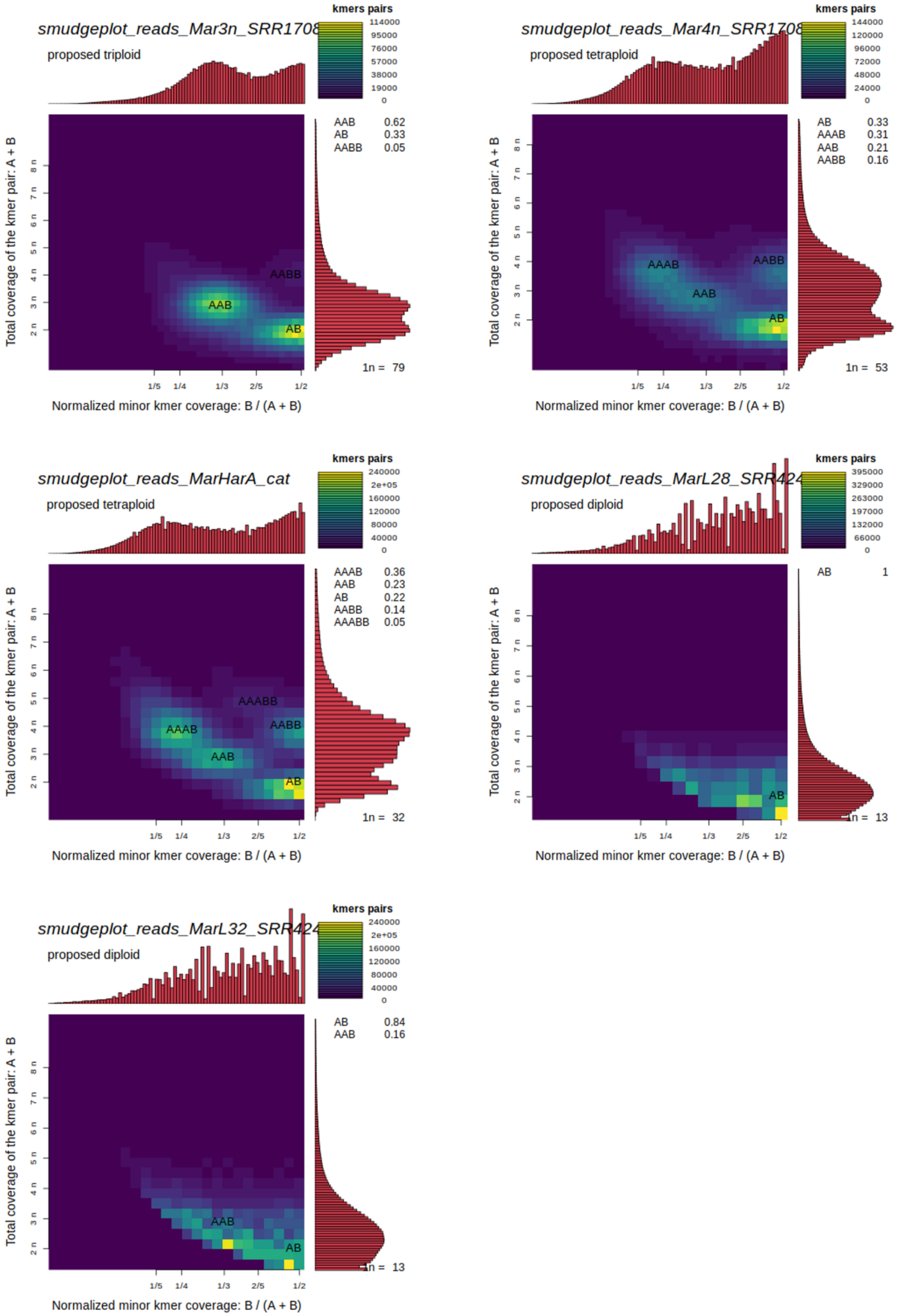



**Supplementary Figure 3**: Smudgeplot results for *Meloidogyne arenaria* samples (with starin L28 and L32 show casing low coverage. Raw sequence data was processed using Jelly fish v.2.3.0 and smudge plot v.0.2.5

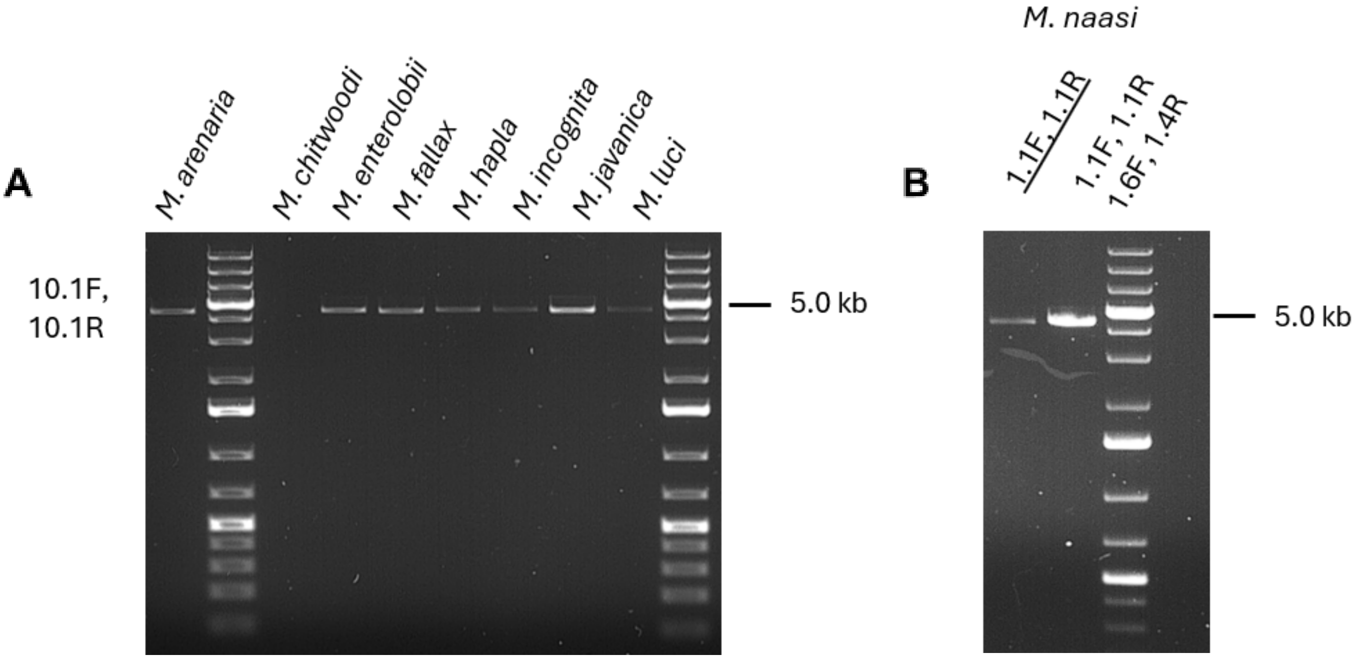


**Supplementary Figure 4:** Wet-lab validation of the long-range PCR assay using DNA from *M. arenaria*, *M. chitwoodi*, *M. enterolobii*, *M. fallax*, *M. hapla*, *M. incognita*, *M. javanica*, *M. luci* and *M. naasi* (left to right). (A) Amplification using primer pair 10.1F/10.1R produced the expected ~5 kb fragment for all tested species except *M. chitwoodi*. (B) Amplification using primer pair 1.1F/1.1R and modified primer pair 1.6F/1.4R produced the expected ~5 kb fragment for *M. naasi*
