## Supplementary document 2 for "*Meloidogyne* Mitochondrial Phylogeny: Establishing a New Species Identification Strategy for Root-Knot Nematodes"

The following document contains a maximum likelihood phylogeny for each of the 12 PCGs and 2 rRNAs individually.
Support values displayed are (aLRT/UFBootstrap).
The tree is rooted at midpoint and branch length is ignored for clarity.

### rrn12

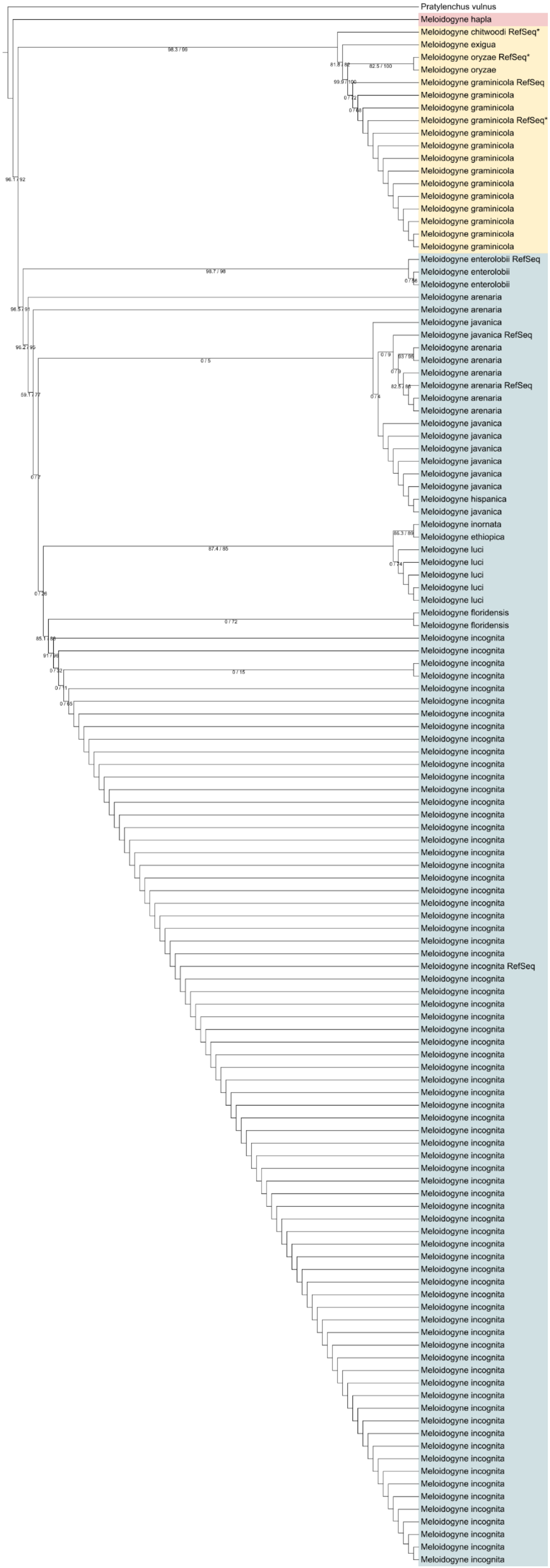

98.3 / 99
81.8 / 82
82.5 / 100
99.9 / 100
0 / 72
0 / 68
96.1 / 92
98.7 / 98
0 / 56
96.5 / 91
96.2 / 95
59.1 / 77
0 / 5
0 / 9
93 / 95
0 / 9
82.5 / 86
0 / 4
0 / 7
86.3 / 89
87.4 / 85
0 / 74
0 / 26
0 / 72
85.1 / 86
91 / 96
0 / 32
0 / 15
0 / 11
0 / 65
Pratylenchus vulnus
Meloidogyne hapla
Meloidogyne chitwoodi RefSeq*
Meloidogyne exigua
Meloidogyne oryzae RefSeq*
Meloidogyne oryzae
Meloidogyne graminicola RefSeq
Meloidogyne graminicola
Meloidogyne graminicola
Meloidogyne graminicola RefSeq*
Meloidogyne graminicola
Meloidogyne graminicola
Meloidogyne graminicola
Meloidogyne graminicola
Meloidogyne graminicola
Meloidogyne graminicola
Meloidogyne graminicola
Meloidogyne graminicola
Meloidogyne graminicola
Meloidogyne graminicola
Meloidogyne enterolobii RefSeq
Meloidogyne enterolobii
Meloidogyne enterolobii
Meloidogyne arenaria
Meloidogyne arenaria
Meloidogyne javanica
Meloidogyne javanica RefSeq
Meloidogyne arenaria
Meloidogyne arenaria
Meloidogyne arenaria
Meloidogyne arenaria RefSeq
Meloidogyne arenaria
Meloidogyne arenaria
Meloidogyne javanica
Meloidogyne javanica
Meloidogyne javanica
Meloidogyne javanica
Meloidogyne javanica
Meloidogyne javanica
Meloidogyne hispanica
Meloidogyne javanica
Meloidogyne inornata
Meloidogyne ethiopica
Meloidogyne luci
Meloidogyne luci
Meloidogyne luci
Meloidogyne luci
Meloidogyne luci
Meloidogyne floridensis
Meloidogyne floridensis
Meloidogyne incognita
Meloidogyne incognita
Meloidogyne incognita
Meloidogyne incognita
Meloidogyne incognita
Meloidogyne incognita
Meloidogyne incognita
Meloidogyne incognita
Meloidogyne incognita
Meloidogyne incognita
Meloidogyne incognita
Meloidogyne incognita
Meloidogyne incognita
Meloidogyne incognita
Meloidogyne incognita
Meloidogyne incognita
Meloidogyne incognita
Meloidogyne incognita
Meloidogyne incognita
Meloidogyne incognita
Meloidogyne incognita
Meloidogyne incognita
Meloidogyne incognita
Meloidogyne incognita
Meloidogyne incognita
Meloidogyne incognita
Meloidogyne incognita RefSeq
Meloidogyne incognita
Meloidogyne incognita
Meloidogyne incognita
Meloidogyne incognita
Meloidogyne incognita
Meloidogyne incognita
Meloidogyne incognita
Meloidogyne incognita
Meloidogyne incognita
Meloidogyne incognita
Meloidogyne incognita
Meloidogyne incognita
Meloidogyne incognita
Meloidogyne incognita
Meloidogyne incognita
Meloidogyne incognita
Meloidogyne incognita
Meloidogyne incognita
Meloidogyne incognita
Meloidogyne incognita
Meloidogyne incognita
Meloidogyne incognita
Meloidogyne incognita
Meloidogyne incognita
Meloidogyne incognita
Meloidogyne incognita
Meloidogyne incognita
Meloidogyne incognita
Meloidogyne incognita
Meloidogyne incognita
Meloidogyne incognita
Meloidogyne incognita
Meloidogyne incognita
Meloidogyne incognita
Meloidogyne incognita
Meloidogyne incognita
Meloidogyne incognita
Meloidogyne incognita
Meloidogyne incognita
Meloidogyne incognita
Meloidogyne incognita
Meloidogyne incognita
Meloidogyne incognita
Meloidogyne incognita
Meloidogyne incognita
Meloidogyne incognita
Meloidogyne incognita


# ND6

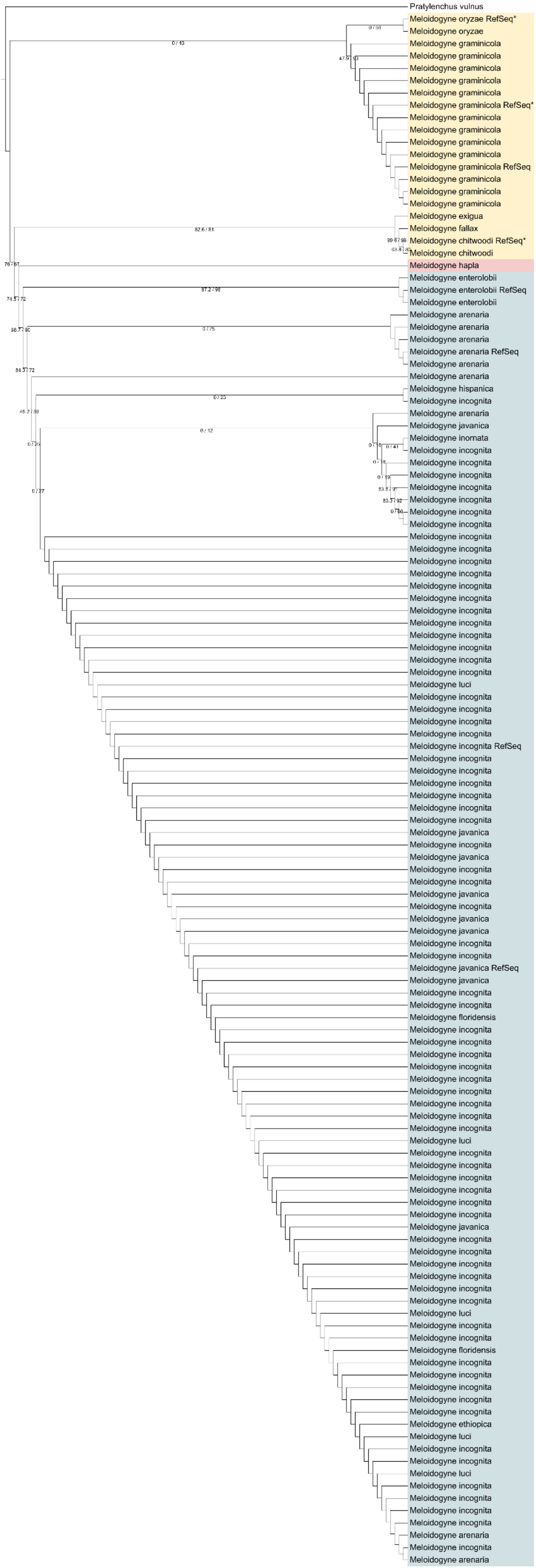

0 / 59
0 / 43
47.9 / 93
82.6 / 81
99.6 / 99
63.8 / 80
76 / 67
87.2 / 98
74.5 / 72
0 / 75
88.7 / 90
84.3 / 72
0 / 23
45.2 / 59
0 / 12
0 / 25
0 / 16
0 / 41
0 / 18
0 / 19
83.8 / 91
83.3 / 92
0 / 86
0 / 27
Pratylenchus vulnus
Meloidogyne oryzae RefSeq*
Meloidogyne oryzae
Meloidogyne graminicola
Meloidogyne graminicola
Meloidogyne graminicola
Meloidogyne graminicola
Meloidogyne graminicola
Meloidogyne graminicola RefSeq*
Meloidogyne graminicola
Meloidogyne graminicola
Meloidogyne graminicola
Meloidogyne graminicola
Meloidogyne graminicola RefSeq
Meloidogyne graminicola
Meloidogyne graminicola
Meloidogyne graminicola
Meloidogyne exigua
Meloidogyne fallax
Meloidogyne chitwoodi RefSeq*
Meloidogyne chitwoodi
Meloidogyne hapla
Meloidogyne enterolobii
Meloidogyne enterolobii RefSeq
Meloidogyne enterolobii
Meloidogyne arenaria
Meloidogyne arenaria
Meloidogyne arenaria
Meloidogyne arenaria RefSeq
Meloidogyne arenaria
Meloidogyne arenaria
Meloidogyne hispanica
Meloidogyne incognita
Meloidogyne arenaria
Meloidogyne javanica
Meloidogyne inornata
Meloidogyne incognita
Meloidogyne incognita
Meloidogyne incognita
Meloidogyne incognita
Meloidogyne incognita
Meloidogyne incognita
Meloidogyne incognita
Meloidogyne incognita
Meloidogyne incognita
Meloidogyne incognita
Meloidogyne incognita
Meloidogyne incognita
Meloidogyne incognita
Meloidogyne incognita
Meloidogyne incognita
Meloidogyne incognita
Meloidogyne incognita
Meloidogyne incognita
Meloidogyne incognita
Meloidogyne luci
Meloidogyne incognita
Meloidogyne incognita
Meloidogyne incognita
Meloidogyne incognita
Meloidogyne incognita RefSeq
Meloidogyne incognita
Meloidogyne incognita
Meloidogyne incognita
Meloidogyne incognita
Meloidogyne incognita
Meloidogyne incognita
Meloidogyne javanica
Meloidogyne incognita
Meloidogyne javanica
Meloidogyne incognita
Meloidogyne incognita
Meloidogyne javanica
Meloidogyne incognita
Meloidogyne javanica
Meloidogyne javanica
Meloidogyne incognita
Meloidogyne incognita
Meloidogyne javanica RefSeq
Meloidogyne javanica
Meloidogyne incognita
Meloidogyne incognita
Meloidogyne floridensis
Meloidogyne incognita
Meloidogyne incognita
Meloidogyne incognita
Meloidogyne incognita
Meloidogyne incognita
Meloidogyne incognita
Meloidogyne incognita
Meloidogyne incognita
Meloidogyne incognita
Meloidogyne luci
Meloidogyne incognita
Meloidogyne incognita
Meloidogyne incognita
Meloidogyne incognita
Meloidogyne incognita
Meloidogyne incognita
Meloidogyne javanica
Meloidogyne incognita
Meloidogyne incognita
Meloidogyne incognita
Meloidogyne incognita
Meloidogyne incognita
Meloidogyne incognita
Meloidogyne luci
Meloidogyne incognita
Meloidogyne incognita
Meloidogyne floridensis
Meloidogyne incognita
Meloidogyne incognita
Meloidogyne incognita
Meloidogyne incognita
Meloidogyne incognita
Meloidogyne ethiopica
Meloidogyne luci
Meloidogyne incognita
Meloidogyne incognita
Meloidogyne luci
Meloidogyne incognita
Meloidogyne incognita
Meloidogyne incognita
Meloidogyne incognita
Meloidogyne arenaria
Meloidogyne incognita
Meloidogyne arenaria

# ND5

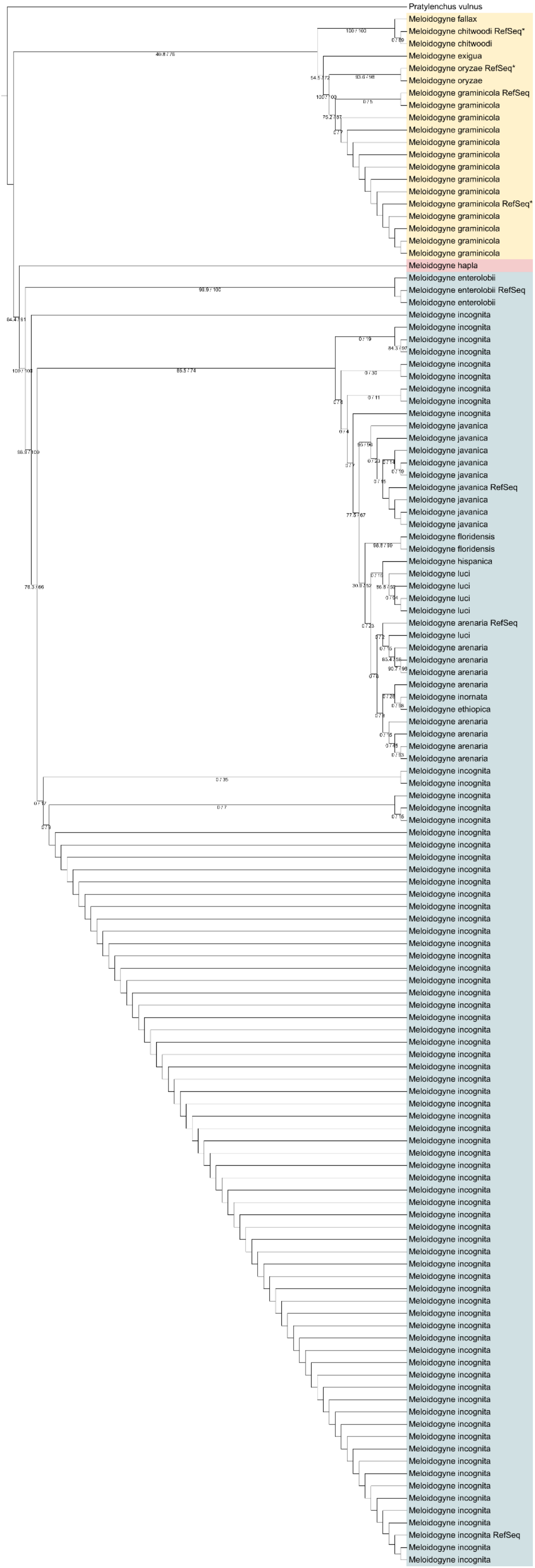

Pratylenchus vulnus
Meloidogyne fallax
Meloidogyne chitwoodi RefSeq*
Meloidogyne chitwoodi
Meloidogyne exigua
Meloidogyne oryzae RefSeq*
Meloidogyne oryzae
Meloidogyne graminicola RefSeq
Meloidogyne graminicola
Meloidogyne graminicola
Meloidogyne graminicola
Meloidogyne graminicola
Meloidogyne graminicola
Meloidogyne graminicola
Meloidogyne graminicola
Meloidogyne graminicola
Meloidogyne graminicola RefSeq*
Meloidogyne graminicola
Meloidogyne graminicola
Meloidogyne graminicola
Meloidogyne graminicola
Meloidogyne hapla
Meloidogyne enterolobii
Meloidogyne enterolobii RefSeq
Meloidogyne enterolobii
Meloidogyne incognita
Meloidogyne incognita
Meloidogyne incognita
Meloidogyne incognita
Meloidogyne incognita
Meloidogyne incognita
Meloidogyne incognita
Meloidogyne incognita
Meloidogyne incognita
Meloidogyne javanica
Meloidogyne javanica
Meloidogyne javanica
Meloidogyne javanica
Meloidogyne javanica
Meloidogyne javanica RefSeq
Meloidogyne javanica
Meloidogyne javanica
Meloidogyne javanica
Meloidogyne floridensis
Meloidogyne floridensis
Meloidogyne hispanica
Meloidogyne luci
Meloidogyne luci
Meloidogyne luci
Meloidogyne luci
Meloidogyne arenaria RefSeq
Meloidogyne luci
Meloidogyne arenaria
Meloidogyne arenaria
Meloidogyne arenaria
Meloidogyne arenaria
Meloidogyne inornata
Meloidogyne ethiopica
Meloidogyne arenaria
Meloidogyne arenaria
Meloidogyne arenaria
Meloidogyne arenaria
Meloidogyne incognita
Meloidogyne incognita
Meloidogyne incognita
Meloidogyne incognita
Meloidogyne incognita
Meloidogyne incognita
Meloidogyne incognita
Meloidogyne incognita
Meloidogyne incognita
Meloidogyne incognita
Meloidogyne incognita
Meloidogyne incognita
Meloidogyne incognita
Meloidogyne incognita
Meloidogyne incognita
Meloidogyne incognita
Meloidogyne incognita
Meloidogyne incognita
Meloidogyne incognita
Meloidogyne incognita
Meloidogyne incognita
Meloidogyne incognita
Meloidogyne incognita
Meloidogyne incognita
Meloidogyne incognita
Meloidogyne incognita
Meloidogyne incognita
Meloidogyne incognita
Meloidogyne incognita
Meloidogyne incognita
Meloidogyne incognita
Meloidogyne incognita
Meloidogyne incognita
Meloidogyne incognita
Meloidogyne incognita
Meloidogyne incognita
Meloidogyne incognita
Meloidogyne incognita
Meloidogyne incognita
Meloidogyne incognita
Meloidogyne incognita
Meloidogyne incognita
Meloidogyne incognita
Meloidogyne incognita
Meloidogyne incognita
Meloidogyne incognita
Meloidogyne incognita
Meloidogyne incognita
Meloidogyne incognita
Meloidogyne incognita
Meloidogyne incognita
Meloidogyne incognita
Meloidogyne incognita
Meloidogyne incognita
Meloidogyne incognita
Meloidogyne incognita
Meloidogyne incognita
Meloidogyne incognita
Meloidogyne incognita
Meloidogyne incognita
Meloidogyne incognita
Meloidogyne incognita
Meloidogyne incognita RefSeq
Meloidogyne incognita
Meloidogyne incognita
100 / 100
0 / 89
40.8 / 76
54.5 / 72
93.6 / 98
100 / 100
0 / 5
75.2 / 87
0 / 7
99.9 / 100
84.4 / 91
0 / 19
84.3 / 97
100 / 100
85.5 / 74
0 / 30
0 / 11
0 / 6
0 / 4
95 / 96
98.9 / 100
0 / 23
0 / 14
0 / 7
0 / 19
0 / 15
77.5 / 67
98.8 / 99
0 / 15
30.9 / 52
86.8 / 59
78.3 / 66
0 / 94
0 / 23
0 / 2
0 / 15
85.4 / 58
90.7 / 98
0 / 8
0 / 28
0 / 98
0 / 8
0 / 15
0 / 45
0 / 93
0 / 35
0 / 17
0 / 7
0 / 15
0 / 9


# ND4l

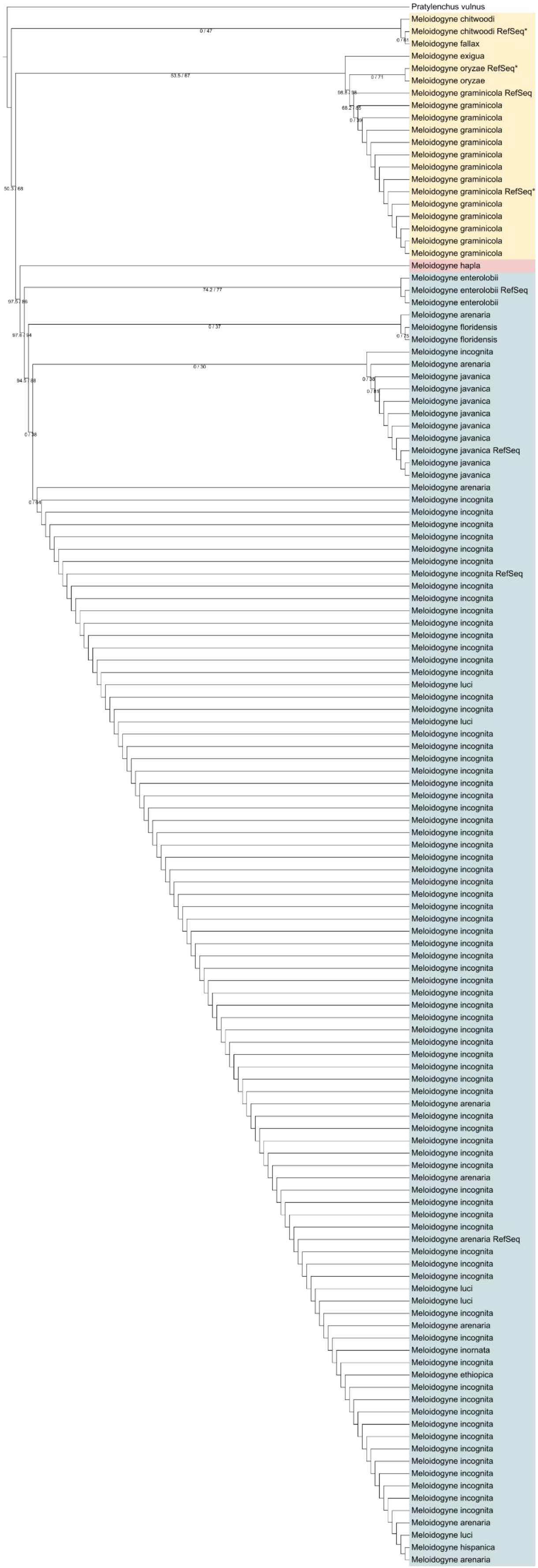

Pratylenchus vulnus
Meloidogyne chitwoodi
Meloidogyne chitwoodi RefSeq*
Meloidogyne fallax
Meloidogyne exigua
Meloidogyne oryzae RefSeq*
Meloidogyne oryzae
Meloidogyne graminicola RefSeq
Meloidogyne graminicola
Meloidogyne graminicola
Meloidogyne graminicola
Meloidogyne graminicola
Meloidogyne graminicola
Meloidogyne graminicola
Meloidogyne graminicola
Meloidogyne graminicola RefSeq*
Meloidogyne graminicola
Meloidogyne graminicola
Meloidogyne graminicola
Meloidogyne graminicola
Meloidogyne graminicola
Meloidogyne hapla
Meloidogyne enterolobii
Meloidogyne enterolobii RefSeq
Meloidogyne enterolobii
Meloidogyne arenaria
Meloidogyne floridensis
Meloidogyne floridensis
Meloidogyne incognita
Meloidogyne arenaria
Meloidogyne javanica
Meloidogyne javanica
Meloidogyne javanica
Meloidogyne javanica
Meloidogyne javanica
Meloidogyne javanica
Meloidogyne javanica RefSeq
Meloidogyne javanica
Meloidogyne javanica
Meloidogyne arenaria
Meloidogyne incognita
Meloidogyne incognita
Meloidogyne incognita
Meloidogyne incognita
Meloidogyne incognita
Meloidogyne incognita
Meloidogyne incognita RefSeq
Meloidogyne incognita
Meloidogyne incognita
Meloidogyne incognita
Meloidogyne incognita
Meloidogyne incognita
Meloidogyne incognita
Meloidogyne incognita
Meloidogyne incognita
Meloidogyne luci
Meloidogyne incognita
Meloidogyne incognita
Meloidogyne luci
Meloidogyne incognita
Meloidogyne incognita
Meloidogyne incognita
Meloidogyne incognita
Meloidogyne incognita
Meloidogyne incognita
Meloidogyne incognita
Meloidogyne incognita
Meloidogyne incognita
Meloidogyne incognita
Meloidogyne incognita
Meloidogyne incognita
Meloidogyne incognita
Meloidogyne incognita
Meloidogyne incognita
Meloidogyne incognita
Meloidogyne incognita
Meloidogyne incognita
Meloidogyne incognita
Meloidogyne incognita
Meloidogyne incognita
Meloidogyne incognita
Meloidogyne incognita
Meloidogyne incognita
Meloidogyne incognita
Meloidogyne incognita
Meloidogyne incognita
Meloidogyne incognita
Meloidogyne incognita
Meloidogyne incognita
Meloidogyne arenaria
Meloidogyne incognita
Meloidogyne incognita
Meloidogyne incognita
Meloidogyne incognita
Meloidogyne incognita
Meloidogyne arenaria
Meloidogyne incognita
Meloidogyne incognita
Meloidogyne incognita
Meloidogyne incognita
Meloidogyne arenaria RefSeq
Meloidogyne incognita
Meloidogyne incognita
Meloidogyne incognita
Meloidogyne luci
Meloidogyne luci
Meloidogyne incognita
Meloidogyne arenaria
Meloidogyne incognita
Meloidogyne inornata
Meloidogyne incognita
Meloidogyne ethiopica
Meloidogyne incognita
Meloidogyne incognita
Meloidogyne incognita
Meloidogyne incognita
Meloidogyne incognita
Meloidogyne incognita
Meloidogyne incognita
Meloidogyne incognita
Meloidogyne incognita
Meloidogyne incognita
Meloidogyne incognita
Meloidogyne arenaria
Meloidogyne luci
Meloidogyne hispanica
Meloidogyne arenaria
0 / 47
0 / 61
53.5 / 67
0 / 71
98.8 / 98
68.2 / 85
0 / 39
50.3 / 68
74.2 / 77
97.5 / 86
0 / 37
97.6 / 94
0 / 75
0 / 30
0 / 38
94.5 / 88
0 / 81
0 / 38
0 / 64

# ND4

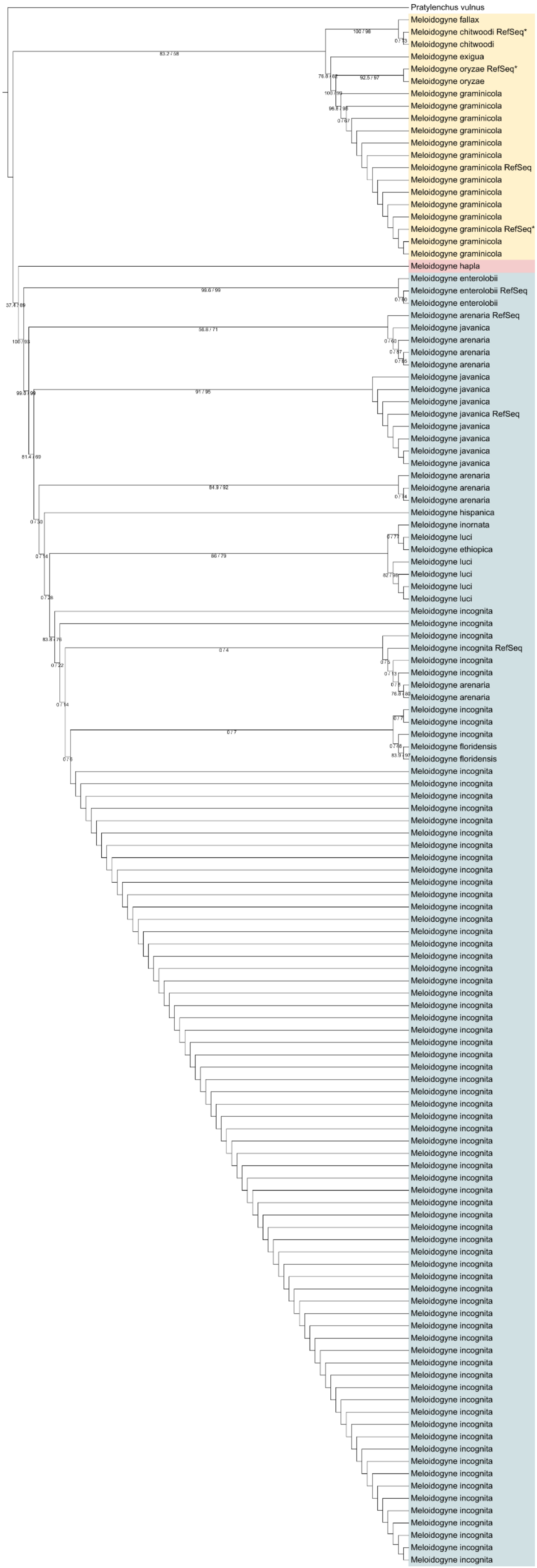


Pratylenchus vulnus
Meloidogyne fallax
Meloidogyne chitwoodi RefSeq*
Meloidogyne chitwoodi
Meloidogyne exigua
Meloidogyne oryzae RefSeq*
Meloidogyne oryzae
Meloidogyne graminicola
Meloidogyne graminicola
Meloidogyne graminicola
Meloidogyne graminicola
Meloidogyne graminicola
Meloidogyne graminicola
Meloidogyne graminicola RefSeq
Meloidogyne graminicola
Meloidogyne graminicola
Meloidogyne graminicola
Meloidogyne graminicola
Meloidogyne graminicola RefSeq*
Meloidogyne graminicola
Meloidogyne graminicola
Meloidogyne hapla
Meloidogyne enterolobii
Meloidogyne enterolobii RefSeq
Meloidogyne enterolobii
Meloidogyne arenaria RefSeq
Meloidogyne javanica
Meloidogyne arenaria
Meloidogyne arenaria
Meloidogyne arenaria
Meloidogyne javanica
Meloidogyne javanica
Meloidogyne javanica
Meloidogyne javanica RefSeq
Meloidogyne javanica
Meloidogyne javanica
Meloidogyne javanica
Meloidogyne javanica
Meloidogyne arenaria
Meloidogyne arenaria
Meloidogyne arenaria
Meloidogyne hispanica
Meloidogyne inornata
Meloidogyne luci
Meloidogyne ethiopica
Meloidogyne luci
Meloidogyne luci
Meloidogyne luci
Meloidogyne luci
Meloidogyne incognita
Meloidogyne incognita
Meloidogyne incognita
Meloidogyne incognita RefSeq
Meloidogyne incognita
Meloidogyne incognita
Meloidogyne arenaria
Meloidogyne arenaria
Meloidogyne incognita
Meloidogyne incognita
Meloidogyne incognita
Meloidogyne floridensis
Meloidogyne floridensis
Meloidogyne incognita
Meloidogyne incognita
Meloidogyne incognita
Meloidogyne incognita
Meloidogyne incognita
Meloidogyne incognita
Meloidogyne incognita
Meloidogyne incognita
Meloidogyne incognita
Meloidogyne incognita
Meloidogyne incognita
Meloidogyne incognita
Meloidogyne incognita
Meloidogyne incognita
Meloidogyne incognita
Meloidogyne incognita
Meloidogyne incognita
Meloidogyne incognita
Meloidogyne incognita
Meloidogyne incognita
Meloidogyne incognita
Meloidogyne incognita
Meloidogyne incognita
Meloidogyne incognita
Meloidogyne incognita
Meloidogyne incognita
Meloidogyne incognita
Meloidogyne incognita
Meloidogyne incognita
Meloidogyne incognita
Meloidogyne incognita
Meloidogyne incognita
Meloidogyne incognita
Meloidogyne incognita
Meloidogyne incognita
Meloidogyne incognita
Meloidogyne incognita
Meloidogyne incognita
Meloidogyne incognita
Meloidogyne incognita
Meloidogyne incognita
Meloidogyne incognita
Meloidogyne incognita
Meloidogyne incognita
Meloidogyne incognita
Meloidogyne incognita
Meloidogyne incognita
Meloidogyne incognita
Meloidogyne incognita
Meloidogyne incognita
Meloidogyne incognita
Meloidogyne incognita
Meloidogyne incognita
Meloidogyne incognita
Meloidogyne incognita
Meloidogyne incognita
Meloidogyne incognita
Meloidogyne incognita
Meloidogyne incognita
Meloidogyne incognita
Meloidogyne incognita
Meloidogyne incognita
Meloidogyne incognita
Meloidogyne incognita
Meloidogyne incognita
100 / 98
0 / 73
83.2 / 58
76.8 / 82
92.5 / 97
100 / 99
96.8 / 98
0 / 67
99.6 / 99
0 / 60
37.4 / 69
56.8 / 71
0 / 60
100 / 93
0 / 87
0 / 85
91 / 95
99.8 / 99
81.4 / 69
84.9 / 92
0 / 74
0 / 30
0 / 77
86 / 79
0 / 14
82 / 98
0 / 28
83.8 / 76
0 / 4
0 / 5
0 / 22
0 / 13
0 / 8
76.8 / 80
0 / 14
0 / 7
0 / 7
0 / 48
83.9 / 97
0 / 6


# ND3

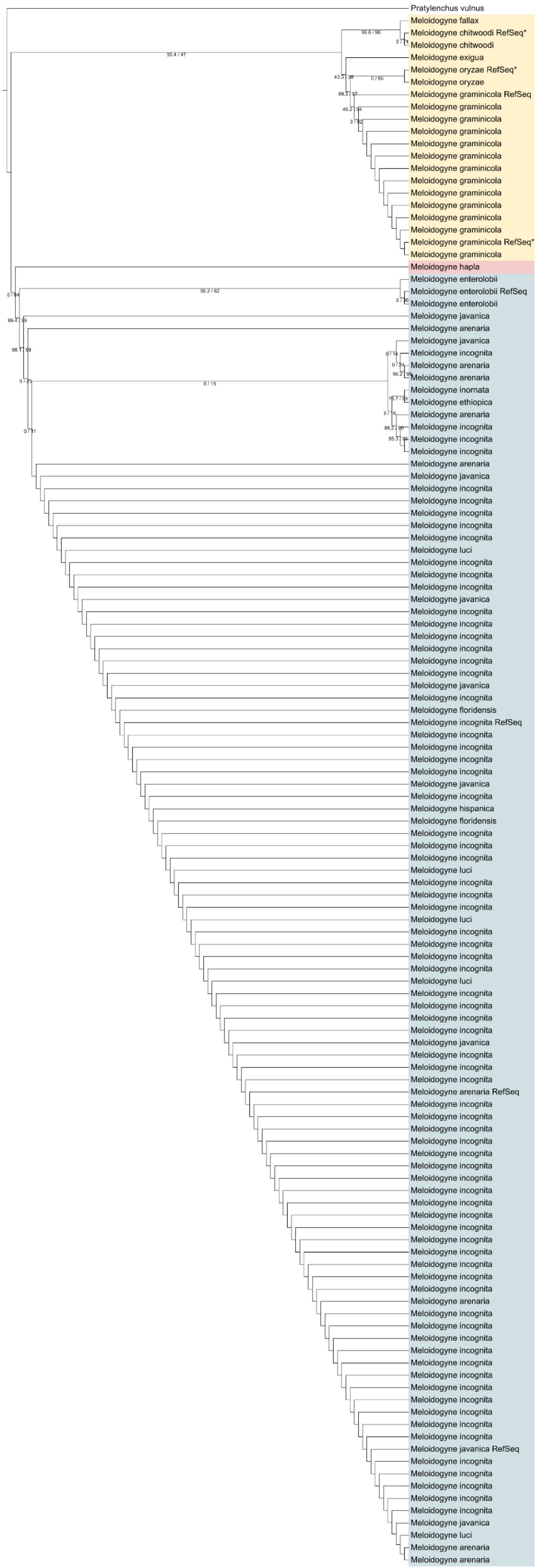


Pratylenchus vulnus
Meloidogyne fallax
Meloidogyne chitwoodi RefSeq*
Meloidogyne chitwoodi
Meloidogyne exigua
Meloidogyne oryzae RefSeq*
Meloidogyne oryzae
Meloidogyne graminicola RefSeq
Meloidogyne graminicola
Meloidogyne graminicola
Meloidogyne graminicola
Meloidogyne graminicola
Meloidogyne graminicola
Meloidogyne graminicola
Meloidogyne graminicola
Meloidogyne graminicola
Meloidogyne graminicola
Meloidogyne graminicola
Meloidogyne graminicola
Meloidogyne graminicola RefSeq*
Meloidogyne graminicola
Meloidogyne hapla
Meloidogyne enterolobii
Meloidogyne enterolobii RefSeq
Meloidogyne enterolobii
Meloidogyne javanica
Meloidogyne arenaria
Meloidogyne javanica
Meloidogyne incognita
Meloidogyne arenaria
Meloidogyne arenaria
Meloidogyne inornata
Meloidogyne ethiopica
Meloidogyne arenaria
Meloidogyne incognita
Meloidogyne incognita
Meloidogyne incognita
Meloidogyne arenaria
Meloidogyne javanica
Meloidogyne incognita
Meloidogyne incognita
Meloidogyne incognita
Meloidogyne incognita
Meloidogyne incognita
Meloidogyne luci
Meloidogyne incognita
Meloidogyne incognita
Meloidogyne incognita
Meloidogyne javanica
Meloidogyne incognita
Meloidogyne incognita
Meloidogyne incognita
Meloidogyne incognita
Meloidogyne incognita
Meloidogyne incognita
Meloidogyne javanica
Meloidogyne incognita
Meloidogyne floridensis
Meloidogyne incognita RefSeq
Meloidogyne incognita
Meloidogyne incognita
Meloidogyne incognita
Meloidogyne incognita
Meloidogyne javanica
Meloidogyne incognita
Meloidogyne hispanica
Meloidogyne floridensis
Meloidogyne incognita
Meloidogyne incognita
Meloidogyne incognita
Meloidogyne luci
Meloidogyne incognita
Meloidogyne incognita
Meloidogyne incognita
Meloidogyne luci
Meloidogyne incognita
Meloidogyne incognita
Meloidogyne incognita
Meloidogyne incognita
Meloidogyne luci
Meloidogyne incognita
Meloidogyne incognita
Meloidogyne incognita
Meloidogyne incognita
Meloidogyne javanica
Meloidogyne incognita
Meloidogyne incognita
Meloidogyne incognita
Meloidogyne arenaria RefSeq
Meloidogyne incognita
Meloidogyne incognita
Meloidogyne incognita
Meloidogyne incognita
Meloidogyne incognita
Meloidogyne incognita
Meloidogyne incognita
Meloidogyne incognita
Meloidogyne incognita
Meloidogyne incognita
Meloidogyne incognita
Meloidogyne incognita
Meloidogyne incognita
Meloidogyne incognita
Meloidogyne incognita
Meloidogyne incognita
Meloidogyne arenaria
Meloidogyne incognita
Meloidogyne incognita
Meloidogyne incognita
Meloidogyne incognita
Meloidogyne incognita
Meloidogyne incognita
Meloidogyne incognita
Meloidogyne incognita
Meloidogyne incognita
Meloidogyne incognita
Meloidogyne incognita
Meloidogyne javanica RefSeq
Meloidogyne incognita
Meloidogyne incognita
Meloidogyne incognita
Meloidogyne incognita
Meloidogyne incognita
Meloidogyne javanica
Meloidogyne luci
Meloidogyne arenaria
Meloidogyne arenaria
99.6 / 96
0 / 74
50.4 / 47
43.3 / 36
0 / 55
99.3 / 97
49.2 / 94
0 / 62
56.2 / 82
0 / 64
0 / 36
99.4 / 99
98.1 / 99
0 / 14
0 / 24
96.2 / 99
0 / 25
0 / 15
76.7 / 89
0 / 16
86.2 / 90
0 / 11
85.3 / 99

### rrn16

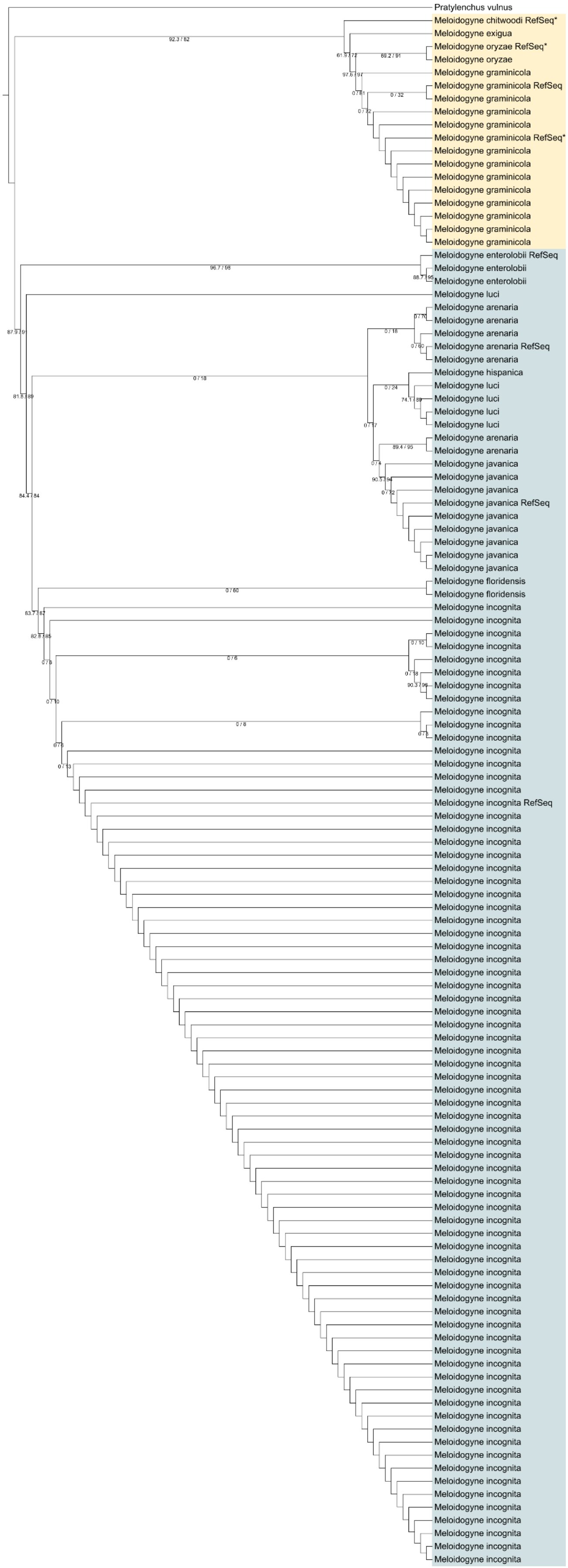


92.3 / 82
61.9 / 72
69.2 / 91
97.6 / 97
0 / 81
0 / 32
0 / 72
96.7 / 98
88.7 / 95
87.9 / 91
0 / 70
0 / 18
0 / 60
0 / 18
0 / 24
81.8 / 89
74.1 / 89
0 / 17
89.4 / 95
0 / 4
90.5 / 94
0 / 72
84.4 / 84
0 / 60
83.7 / 87
82.8 / 85
0 / 10
0 / 6
0 / 8
0 / 18
90.3 / 96
0 / 10
0 / 8
0 / 8
0 / 6
0 / 13
Pratylenchus vulnus
Meloidogyne chitwoodi RefSeq*
Meloidogyne exigua
Meloidogyne oryzae RefSeq*
Meloidogyne oryzae
Meloidogyne graminicola
Meloidogyne graminicola RefSeq
Meloidogyne graminicola
Meloidogyne graminicola
Meloidogyne graminicola
Meloidogyne graminicola RefSeq*
Meloidogyne graminicola
Meloidogyne graminicola
Meloidogyne graminicola
Meloidogyne graminicola
Meloidogyne graminicola
Meloidogyne graminicola
Meloidogyne graminicola
Meloidogyne graminicola
Meloidogyne enterolobii RefSeq
Meloidogyne enterolobii
Meloidogyne enterolobii
Meloidogyne luci
Meloidogyne arenaria
Meloidogyne arenaria
Meloidogyne arenaria
Meloidogyne arenaria RefSeq
Meloidogyne arenaria
Meloidogyne hispanica
Meloidogyne luci
Meloidogyne luci
Meloidogyne luci
Meloidogyne luci
Meloidogyne arenaria
Meloidogyne arenaria
Meloidogyne javanica
Meloidogyne javanica
Meloidogyne javanica
Meloidogyne javanica RefSeq
Meloidogyne javanica
Meloidogyne javanica
Meloidogyne javanica
Meloidogyne javanica
Meloidogyne javanica
Meloidogyne floridensis
Meloidogyne floridensis
Meloidogyne incognita
Meloidogyne incognita
Meloidogyne incognita
Meloidogyne incognita
Meloidogyne incognita
Meloidogyne incognita
Meloidogyne incognita
Meloidogyne incognita
Meloidogyne incognita
Meloidogyne incognita
Meloidogyne incognita
Meloidogyne incognita
Meloidogyne incognita
Meloidogyne incognita
Meloidogyne incognita
Meloidogyne incognita RefSeq
Meloidogyne incognita
Meloidogyne incognita
Meloidogyne incognita
Meloidogyne incognita
Meloidogyne incognita
Meloidogyne incognita
Meloidogyne incognita
Meloidogyne incognita
Meloidogyne incognita
Meloidogyne incognita
Meloidogyne incognita
Meloidogyne incognita
Meloidogyne incognita
Meloidogyne incognita
Meloidogyne incognita
Meloidogyne incognita
Meloidogyne incognita
Meloidogyne incognita
Meloidogyne incognita
Meloidogyne incognita
Meloidogyne incognita
Meloidogyne incognita
Meloidogyne incognita
Meloidogyne incognita
Meloidogyne incognita
Meloidogyne incognita
Meloidogyne incognita
Meloidogyne incognita
Meloidogyne incognita
Meloidogyne incognita
Meloidogyne incognita
Meloidogyne incognita
Meloidogyne incognita
Meloidogyne incognita
Meloidogyne incognita
Meloidogyne incognita
Meloidogyne incognita
Meloidogyne incognita
Meloidogyne incognita
Meloidogyne incognita
Meloidogyne incognita
Meloidogyne incognita
Meloidogyne incognita
Meloidogyne incognita
Meloidogyne incognita
Meloidogyne incognita
Meloidogyne incognita
Meloidogyne incognita
Meloidogyne incognita
Meloidogyne incognita
Meloidogyne incognita
Meloidogyne incognita
Meloidogyne incognita
Meloidogyne incognita
Meloidogyne incognita
Meloidogyne incognita


### ATP6

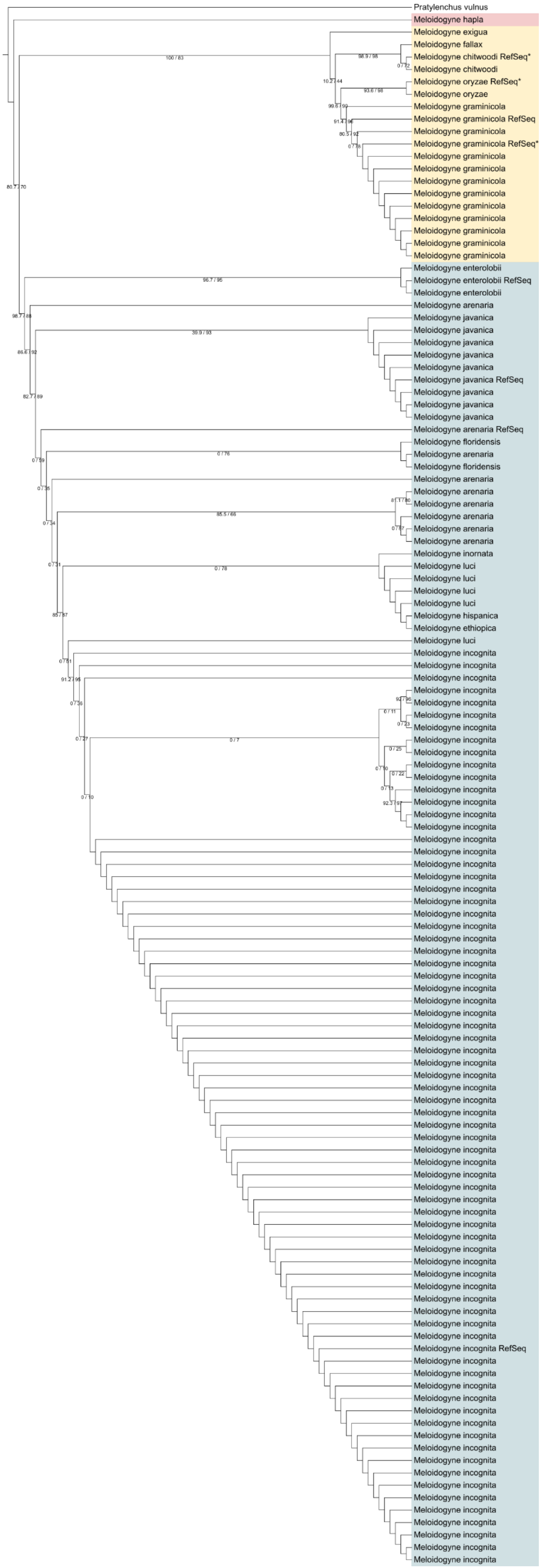


100 / 83
98.9 / 98
0 / 72
10.2 / 44
93.6 / 98
99.6 / 99
91.4 / 96
80.5 / 92
0 / 78
80.7 / 70
96.7 / 95
98.7 / 88
39.9 / 93
86.6 / 92
82.7 / 89
0 / 76
0 / 59
0 / 35
81.1 / 80
85.5 / 66
0 / 34
0 / 87
0 / 31
0 / 78
85 / 87
0 / 51
91.2 / 95
92 / 96
0 / 36
0 / 11
0 / 23
0 / 27
0 / 7
0 / 25
0 / 10
0 / 22
0 / 13
0 / 10
92.3 / 97
Pratylenchus vulnus
Meloidogyne hapla
Meloidogyne exigua
Meloidogyne fallax
Meloidogyne chitwoodi RefSeq*
Meloidogyne chitwoodi
Meloidogyne oryzae RefSeq*
Meloidogyne oryzae
Meloidogyne graminicola
Meloidogyne graminicola RefSeq
Meloidogyne graminicola
Meloidogyne graminicola RefSeq*
Meloidogyne graminicola
Meloidogyne graminicola
Meloidogyne graminicola
Meloidogyne graminicola
Meloidogyne graminicola
Meloidogyne graminicola
Meloidogyne graminicola
Meloidogyne graminicola
Meloidogyne graminicola
Meloidogyne enterolobii
Meloidogyne enterolobii RefSeq
Meloidogyne enterolobii
Meloidogyne arenaria
Meloidogyne javanica
Meloidogyne javanica
Meloidogyne javanica
Meloidogyne javanica
Meloidogyne javanica
Meloidogyne javanica RefSeq
Meloidogyne javanica
Meloidogyne javanica
Meloidogyne javanica
Meloidogyne arenaria RefSeq
Meloidogyne floridensis
Meloidogyne arenaria
Meloidogyne floridensis
Meloidogyne arenaria
Meloidogyne arenaria
Meloidogyne arenaria
Meloidogyne arenaria
Meloidogyne arenaria
Meloidogyne arenaria
Meloidogyne inornata
Meloidogyne luci
Meloidogyne luci
Meloidogyne luci
Meloidogyne luci
Meloidogyne hispanica
Meloidogyne ethiopica
Meloidogyne luci
Meloidogyne incognita
Meloidogyne incognita
Meloidogyne incognita
Meloidogyne incognita
Meloidogyne incognita
Meloidogyne incognita
Meloidogyne incognita
Meloidogyne incognita
Meloidogyne incognita
Meloidogyne incognita
Meloidogyne incognita
Meloidogyne incognita
Meloidogyne incognita
Meloidogyne incognita
Meloidogyne incognita
Meloidogyne incognita
Meloidogyne incognita
Meloidogyne incognita
Meloidogyne incognita
Meloidogyne incognita
Meloidogyne incognita
Meloidogyne incognita
Meloidogyne incognita
Meloidogyne incognita
Meloidogyne incognita
Meloidogyne incognita
Meloidogyne incognita
Meloidogyne incognita
Meloidogyne incognita
Meloidogyne incognita
Meloidogyne incognita
Meloidogyne incognita
Meloidogyne incognita
Meloidogyne incognita
Meloidogyne incognita
Meloidogyne incognita
Meloidogyne incognita
Meloidogyne incognita
Meloidogyne incognita
Meloidogyne incognita
Meloidogyne incognita
Meloidogyne incognita
Meloidogyne incognita
Meloidogyne incognita
Meloidogyne incognita
Meloidogyne incognita
Meloidogyne incognita
Meloidogyne incognita
Meloidogyne incognita
Meloidogyne incognita
Meloidogyne incognita
Meloidogyne incognita
Meloidogyne incognita
Meloidogyne incognita
Meloidogyne incognita
Meloidogyne incognita
Meloidogyne incognita RefSeq
Meloidogyne incognita
Meloidogyne incognita
Meloidogyne incognita
Meloidogyne incognita
Meloidogyne incognita
Meloidogyne incognita
Meloidogyne incognita
Meloidogyne incognita
Meloidogyne incognita
Meloidogyne incognita
Meloidogyne incognita
Meloidogyne incognita
Meloidogyne incognita
Meloidogyne incognita
Meloidogyne incognita
Meloidogyne incognita
Meloidogyne incognita

### COX1

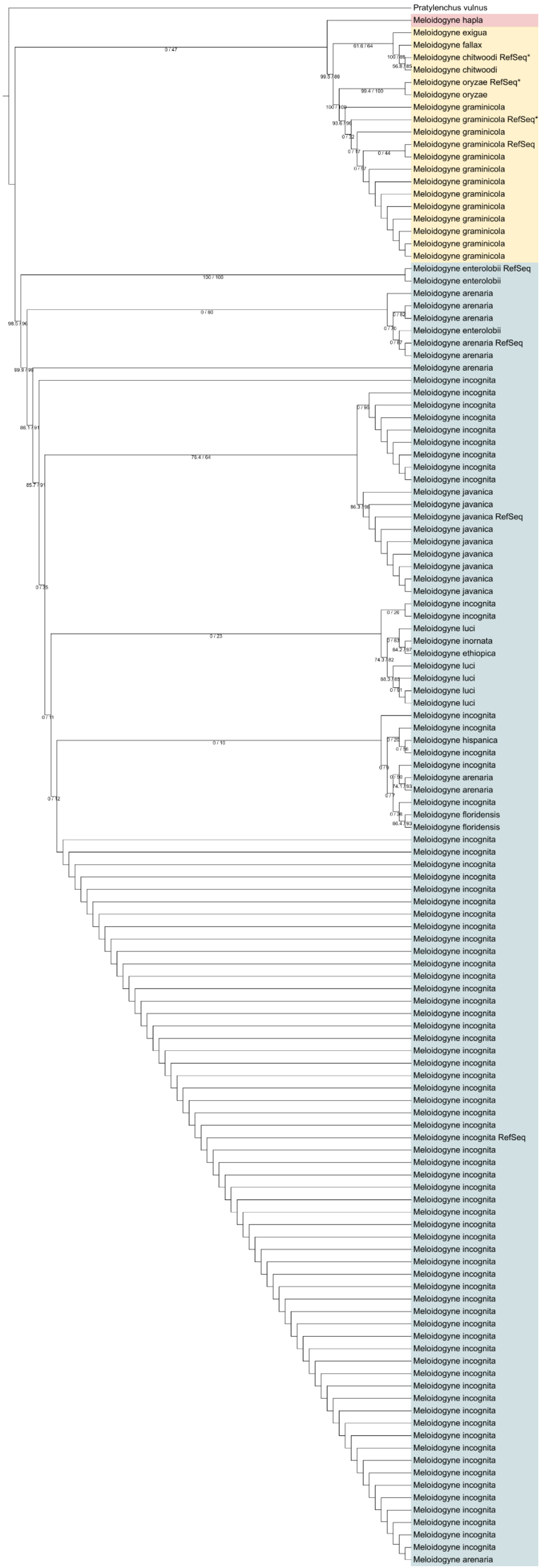


Pratylenchus vulnus
Meloidogyne hapla
Meloidogyne exigua
Meloidogyne fallax
Meloidogyne chitwoodi RefSeq*
Meloidogyne chitwoodi
Meloidogyne oryzae RefSeq*
Meloidogyne oryzae
Meloidogyne graminicola
Meloidogyne graminicola RefSeq*
Meloidogyne graminicola
Meloidogyne graminicola RefSeq
Meloidogyne graminicola
Meloidogyne graminicola
Meloidogyne graminicola
Meloidogyne graminicola
Meloidogyne graminicola
Meloidogyne graminicola
Meloidogyne graminicola
Meloidogyne graminicola
Meloidogyne graminicola
Meloidogyne enterolobii RefSeq
Meloidogyne enterolobii
Meloidogyne arenaria
Meloidogyne arenaria
Meloidogyne arenaria
Meloidogyne enterolobii
Meloidogyne arenaria RefSeq
Meloidogyne arenaria
Meloidogyne arenaria
Meloidogyne incognita
Meloidogyne incognita
Meloidogyne incognita
Meloidogyne incognita
Meloidogyne incognita
Meloidogyne incognita
Meloidogyne incognita
Meloidogyne incognita
Meloidogyne incognita
Meloidogyne javanica
Meloidogyne javanica
Meloidogyne javanica RefSeq
Meloidogyne javanica
Meloidogyne javanica
Meloidogyne javanica
Meloidogyne javanica
Meloidogyne javanica
Meloidogyne javanica
Meloidogyne incognita
Meloidogyne incognita
Meloidogyne luci
Meloidogyne inornata
Meloidogyne ethiopica
Meloidogyne luci
Meloidogyne luci
Meloidogyne luci
Meloidogyne luci
Meloidogyne incognita
Meloidogyne incognita
Meloidogyne hispanica
Meloidogyne incognita
Meloidogyne incognita
Meloidogyne arenaria
Meloidogyne arenaria
Meloidogyne incognita
Meloidogyne floridensis
Meloidogyne floridensis
Meloidogyne incognita
Meloidogyne incognita
Meloidogyne incognita
Meloidogyne incognita
Meloidogyne incognita
Meloidogyne incognita
Meloidogyne incognita
Meloidogyne incognita
Meloidogyne incognita
Meloidogyne incognita
Meloidogyne incognita
Meloidogyne incognita
Meloidogyne incognita
Meloidogyne incognita
Meloidogyne incognita
Meloidogyne incognita
Meloidogyne incognita
Meloidogyne incognita
Meloidogyne incognita
Meloidogyne incognita
Meloidogyne incognita
Meloidogyne incognita
Meloidogyne incognita
Meloidogyne incognita
Meloidogyne incognita RefSeq
Meloidogyne incognita
Meloidogyne incognita
Meloidogyne incognita
Meloidogyne incognita
Meloidogyne incognita
Meloidogyne incognita
Meloidogyne incognita
Meloidogyne incognita
Meloidogyne incognita
Meloidogyne incognita
Meloidogyne incognita
Meloidogyne incognita
Meloidogyne incognita
Meloidogyne incognita
Meloidogyne incognita
Meloidogyne incognita
Meloidogyne incognita
Meloidogyne incognita
Meloidogyne incognita
Meloidogyne incognita
Meloidogyne incognita
Meloidogyne incognita
Meloidogyne incognita
Meloidogyne incognita
Meloidogyne incognita
Meloidogyne incognita
Meloidogyne incognita
Meloidogyne incognita
Meloidogyne incognita
Meloidogyne incognita
Meloidogyne incognita
Meloidogyne incognita
Meloidogyne incognita
Meloidogyne arenaria
0 / 47
61.6 / 64
100 / 88
56.8 / 85
99.5 / 86
99.4 / 100
100 / 100
93.6 / 96
0 / 32
0 / 17
0 / 44
0 / 57
100 / 100
0 / 80
0 / 82
98.5 / 96
0 / 70
0 / 87
99.9 / 99
0 / 96
86.1 / 91
76.4 / 64
85.7 / 91
86.3 / 96
0 / 35
0 / 26
0 / 23
0 / 83
84.2 / 97
74.3 / 82
88.3 / 85
0 / 91
0 / 11
0 / 20
0 / 10
0 / 56
0 / 9
0 / 50
74.1 / 93
0 / 7
0 / 12
0 / 26
86.4 / 93


### COX2

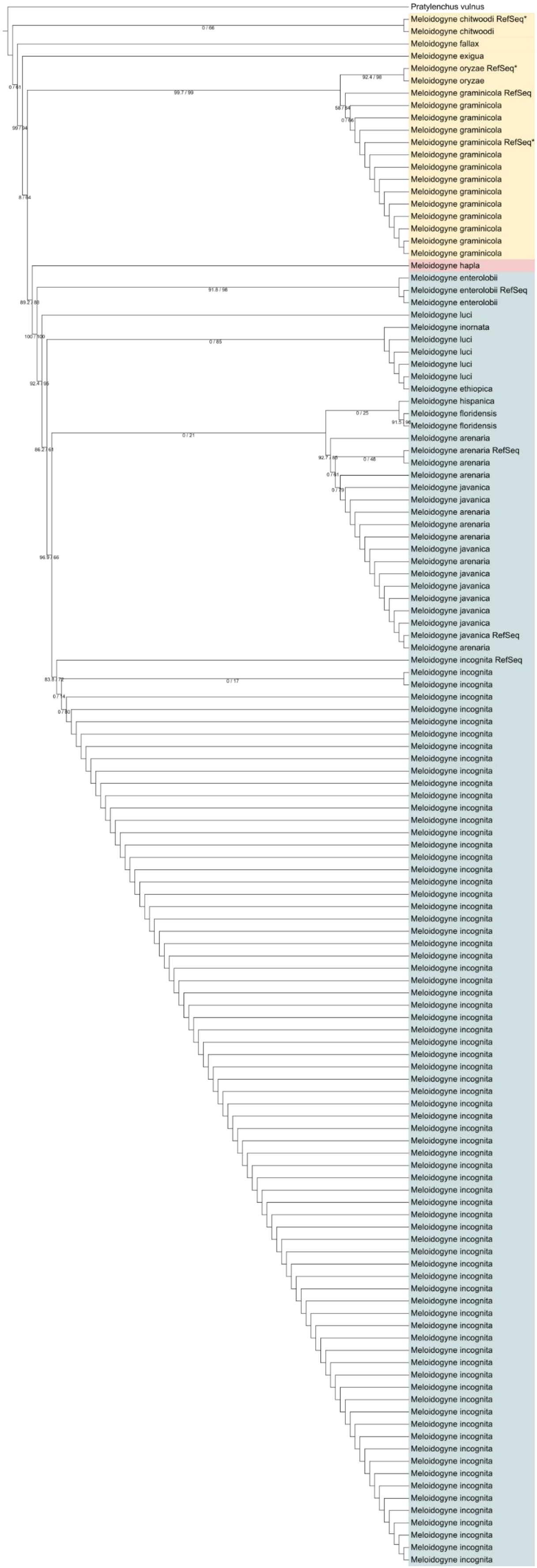


Pratylenchus vulnus
Meloidogyne chitwoodi RefSeq*
Meloidogyne chitwoodi
Meloidogyne fallax
Meloidogyne exigua
Meloidogyne oryzae RefSeq*
Meloidogyne oryzae
Meloidogyne graminicola RefSeq
Meloidogyne graminicola
Meloidogyne graminicola
Meloidogyne graminicola
Meloidogyne graminicola RefSeq*
Meloidogyne graminicola
Meloidogyne graminicola
Meloidogyne graminicola
Meloidogyne graminicola
Meloidogyne graminicola
Meloidogyne graminicola
Meloidogyne graminicola
Meloidogyne graminicola
Meloidogyne graminicola
Meloidogyne hapla
Meloidogyne enterolobii
Meloidogyne enterolobii RefSeq
Meloidogyne enterolobii
Meloidogyne luci
Meloidogyne inornata
Meloidogyne luci
Meloidogyne luci
Meloidogyne luci
Meloidogyne luci
Meloidogyne ethiopica
Meloidogyne hispanica
Meloidogyne floridensis
Meloidogyne floridensis
Meloidogyne arenaria
Meloidogyne arenaria RefSeq
Meloidogyne arenaria
Meloidogyne arenaria
Meloidogyne javanica
Meloidogyne javanica
Meloidogyne arenaria
Meloidogyne arenaria
Meloidogyne arenaria
Meloidogyne javanica
Meloidogyne arenaria
Meloidogyne javanica
Meloidogyne javanica
Meloidogyne javanica
Meloidogyne javanica
Meloidogyne javanica
Meloidogyne javanica RefSeq
Meloidogyne arenaria
Meloidogyne incognita RefSeq
Meloidogyne incognita
Meloidogyne incognita
Meloidogyne incognita
Meloidogyne incognita
Meloidogyne incognita
Meloidogyne incognita
Meloidogyne incognita
Meloidogyne incognita
Meloidogyne incognita
Meloidogyne incognita
Meloidogyne incognita
Meloidogyne incognita
Meloidogyne incognita
Meloidogyne incognita
Meloidogyne incognita
Meloidogyne incognita
Meloidogyne incognita
Meloidogyne incognita
Meloidogyne incognita
Meloidogyne incognita
Meloidogyne incognita
Meloidogyne incognita
Meloidogyne incognita
Meloidogyne incognita
Meloidogyne incognita
Meloidogyne incognita
Meloidogyne incognita
Meloidogyne incognita
Meloidogyne incognita
Meloidogyne incognita
Meloidogyne incognita
Meloidogyne incognita
Meloidogyne incognita
Meloidogyne incognita
Meloidogyne incognita
Meloidogyne incognita
Meloidogyne incognita
Meloidogyne incognita
Meloidogyne incognita
Meloidogyne incognita
Meloidogyne incognita
Meloidogyne incognita
Meloidogyne incognita
Meloidogyne incognita
Meloidogyne incognita
Meloidogyne incognita
Meloidogyne incognita
Meloidogyne incognita
Meloidogyne incognita
Meloidogyne incognita
Meloidogyne incognita
Meloidogyne incognita
Meloidogyne incognita
Meloidogyne incognita
Meloidogyne incognita
Meloidogyne incognita
Meloidogyne incognita
Meloidogyne incognita
Meloidogyne incognita
Meloidogyne incognita
Meloidogyne incognita
Meloidogyne incognita
Meloidogyne incognita
Meloidogyne incognita
Meloidogyne incognita
Meloidogyne incognita
Meloidogyne incognita
Meloidogyne incognita
Meloidogyne incognita
Meloidogyne incognita
Meloidogyne incognita
Meloidogyne incognita
Meloidogyne incognita
0 / 66
92.4 / 98
0 / 61
99.7 / 99
58 / 84
0 / 66
99 / 94
8 / 64
91.8 / 98
89.2 / 88
100 / 100
0 / 85
92.4 / 95
0 / 25
91.5 / 96
0 / 21
86.2 / 61
92.7 / 85
0 / 48
0 / 61
0 / 79
96.9 / 66
83.8 / 72
0 / 17
0 / 14
0 / 80

### COX3

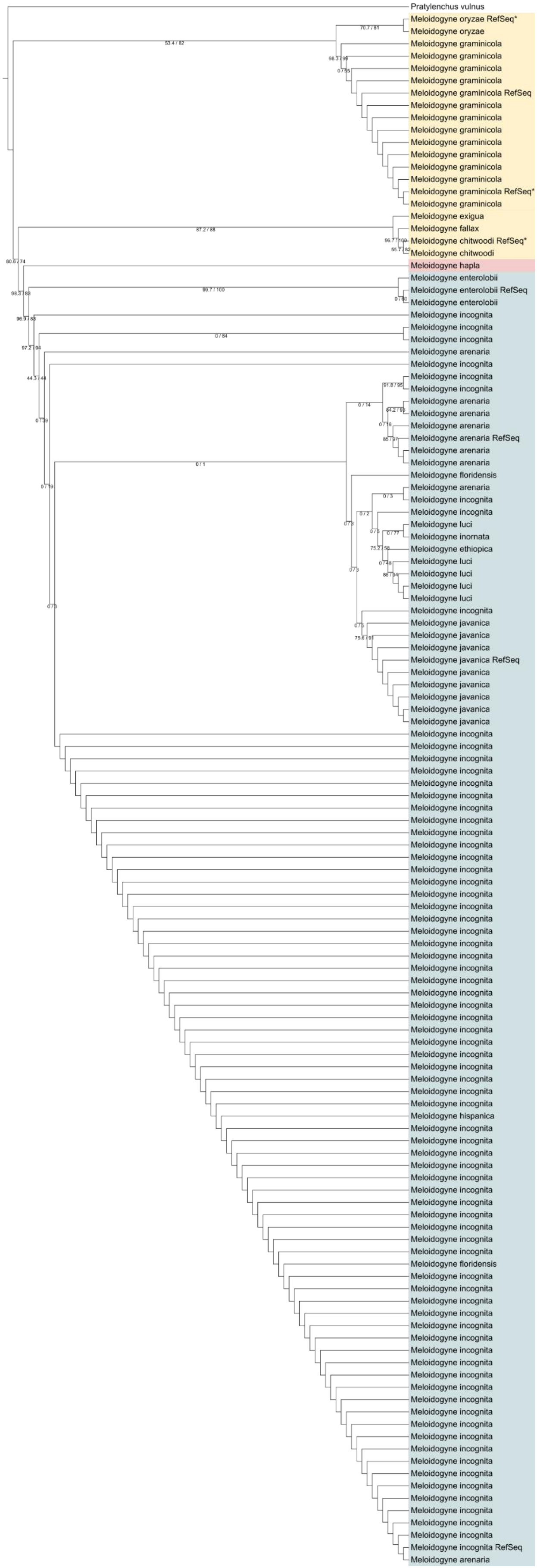


Pratylenchus vulnus
Meloidogyne oryzae RefSeq*
Meloidogyne oryzae
Meloidogyne graminicola
Meloidogyne graminicola
Meloidogyne graminicola
Meloidogyne graminicola
Meloidogyne graminicola RefSeq
Meloidogyne graminicola
Meloidogyne graminicola
Meloidogyne graminicola
Meloidogyne graminicola
Meloidogyne graminicola
Meloidogyne graminicola
Meloidogyne graminicola
Meloidogyne graminicola RefSeq*
Meloidogyne graminicola
Meloidogyne exigua
Meloidogyne fallax
Meloidogyne chitwoodi RefSeq*
Meloidogyne chitwoodi
Meloidogyne hapla
Meloidogyne enterolobii
Meloidogyne enterolobii RefSeq
Meloidogyne enterolobii
Meloidogyne incognita
Meloidogyne incognita
Meloidogyne incognita
Meloidogyne arenaria
Meloidogyne incognita
Meloidogyne incognita
Meloidogyne incognita
Meloidogyne arenaria
Meloidogyne arenaria
Meloidogyne arenaria
Meloidogyne arenaria RefSeq
Meloidogyne arenaria
Meloidogyne arenaria
Meloidogyne floridensis
Meloidogyne arenaria
Meloidogyne incognita
Meloidogyne incognita
Meloidogyne luci
Meloidogyne inornata
Meloidogyne ethiopica
Meloidogyne luci
Meloidogyne luci
Meloidogyne luci
Meloidogyne luci
Meloidogyne incognita
Meloidogyne javanica
Meloidogyne javanica
Meloidogyne javanica
Meloidogyne javanica RefSeq
Meloidogyne javanica
Meloidogyne javanica
Meloidogyne javanica
Meloidogyne javanica
Meloidogyne javanica
Meloidogyne incognita
Meloidogyne incognita
Meloidogyne incognita
Meloidogyne incognita
Meloidogyne incognita
Meloidogyne incognita
Meloidogyne incognita
Meloidogyne incognita
Meloidogyne incognita
Meloidogyne incognita
Meloidogyne incognita
Meloidogyne incognita
Meloidogyne incognita
Meloidogyne incognita
Meloidogyne incognita
Meloidogyne incognita
Meloidogyne incognita
Meloidogyne incognita
Meloidogyne incognita
Meloidogyne incognita
Meloidogyne incognita
Meloidogyne incognita
Meloidogyne incognita
Meloidogyne incognita
Meloidogyne incognita
Meloidogyne incognita
Meloidogyne incognita
Meloidogyne incognita
Meloidogyne incognita
Meloidogyne incognita
Meloidogyne incognita
Meloidogyne hispanica
Meloidogyne incognita
Meloidogyne incognita
Meloidogyne incognita
Meloidogyne incognita
Meloidogyne incognita
Meloidogyne incognita
Meloidogyne incognita
Meloidogyne incognita
Meloidogyne incognita
Meloidogyne incognita
Meloidogyne incognita
Meloidogyne floridensis
Meloidogyne incognita
Meloidogyne incognita
Meloidogyne incognita
Meloidogyne incognita
Meloidogyne incognita
Meloidogyne incognita
Meloidogyne incognita
Meloidogyne incognita
Meloidogyne incognita
Meloidogyne incognita
Meloidogyne incognita
Meloidogyne incognita
Meloidogyne incognita
Meloidogyne incognita
Meloidogyne incognita
Meloidogyne incognita
Meloidogyne incognita
Meloidogyne incognita
Meloidogyne incognita
Meloidogyne incognita
Meloidogyne incognita
Meloidogyne incognita
Meloidogyne incognita RefSeq
Meloidogyne arenaria
70.7 / 81
53.4 / 82
98.3 / 99
0 / 55
87.2 / 88
96.7 / 100
55.7 / 82
80.6 / 74
98.3 / 83
99.7 / 100
0 / 60
96.9 / 83
0 / 84
97.2 / 94
44.3 / 44
91.8 / 95
0 / 14
84.2 / 93
0 / 39
0 / 16
85 / 97
0 / 1
0 / 19
0 / 3
0 / 2
0 / 3
0 / 5
0 / 77
75.2 / 58
0 / 48
0 / 3
86 / 94
0 / 3
0 / 5
75.6 / 91


### CYTB

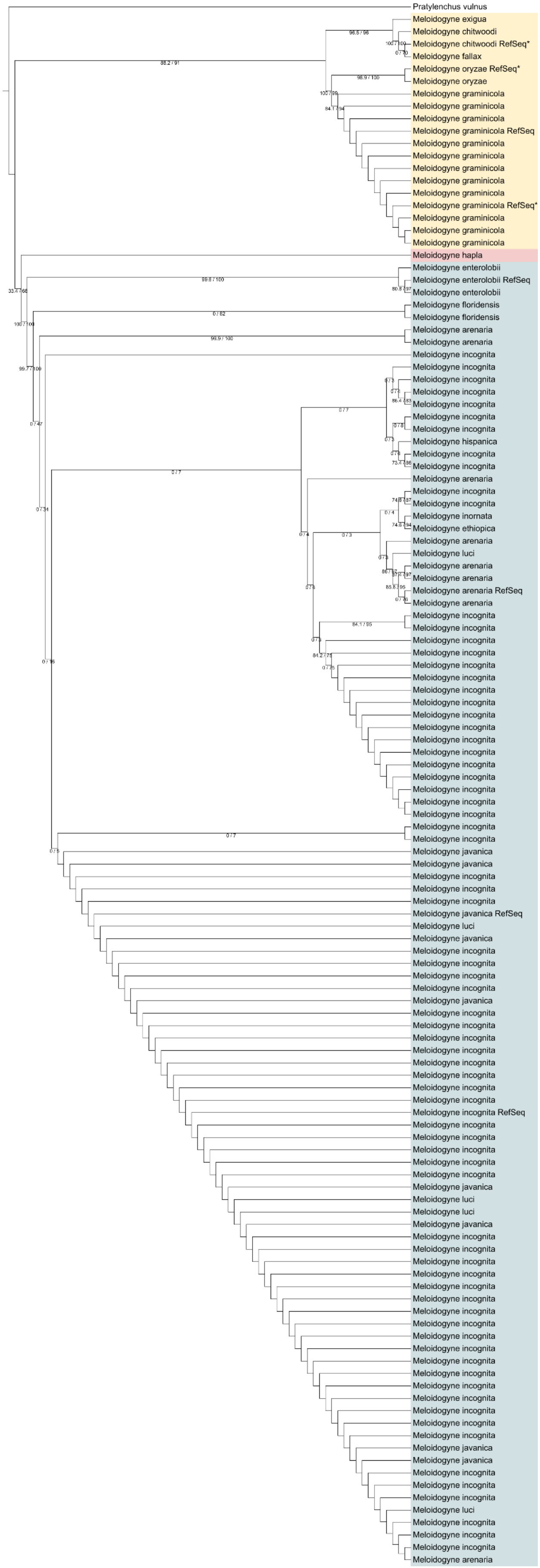


Pratylenchus vulnus
Meloidogyne exigua
Meloidogyne chitwoodi
Meloidogyne chitwoodi RefSeq*
Meloidogyne fallax
Meloidogyne oryzae RefSeq*
Meloidogyne oryzae
Meloidogyne graminicola
Meloidogyne graminicola
Meloidogyne graminicola
Meloidogyne graminicola RefSeq
Meloidogyne graminicola
Meloidogyne graminicola
Meloidogyne graminicola
Meloidogyne graminicola
Meloidogyne graminicola
Meloidogyne graminicola RefSeq*
Meloidogyne graminicola
Meloidogyne graminicola
Meloidogyne graminicola
Meloidogyne hapla
Meloidogyne enterolobii
Meloidogyne enterolobii RefSeq
Meloidogyne enterolobii
Meloidogyne floridensis
Meloidogyne floridensis
Meloidogyne arenaria
Meloidogyne arenaria
Meloidogyne incognita
Meloidogyne incognita
Meloidogyne incognita
Meloidogyne incognita
Meloidogyne incognita
Meloidogyne incognita
Meloidogyne incognita
Meloidogyne hispanica
Meloidogyne incognita
Meloidogyne incognita
Meloidogyne arenaria
Meloidogyne incognita
Meloidogyne incognita
Meloidogyne inornata
Meloidogyne ethiopica
Meloidogyne arenaria
Meloidogyne luci
Meloidogyne arenaria
Meloidogyne arenaria
Meloidogyne arenaria RefSeq
Meloidogyne arenaria
Meloidogyne incognita
Meloidogyne incognita
Meloidogyne incognita
Meloidogyne incognita
Meloidogyne incognita
Meloidogyne incognita
Meloidogyne incognita
Meloidogyne incognita
Meloidogyne incognita
Meloidogyne incognita
Meloidogyne incognita
Meloidogyne incognita
Meloidogyne incognita
Meloidogyne incognita
Meloidogyne incognita
Meloidogyne incognita
Meloidogyne incognita
Meloidogyne incognita
Meloidogyne incognita
Meloidogyne javanica
Meloidogyne javanica
Meloidogyne incognita
Meloidogyne incognita
Meloidogyne incognita
Meloidogyne javanica RefSeq
Meloidogyne luci
Meloidogyne javanica
Meloidogyne incognita
Meloidogyne incognita
Meloidogyne incognita
Meloidogyne incognita
Meloidogyne javanica
Meloidogyne incognita
Meloidogyne incognita
Meloidogyne incognita
Meloidogyne incognita
Meloidogyne incognita
Meloidogyne incognita
Meloidogyne incognita
Meloidogyne incognita
Meloidogyne incognita RefSeq
Meloidogyne incognita
Meloidogyne incognita
Meloidogyne incognita
Meloidogyne incognita
Meloidogyne incognita
Meloidogyne javanica
Meloidogyne luci
Meloidogyne luci
Meloidogyne javanica
Meloidogyne incognita
Meloidogyne incognita
Meloidogyne incognita
Meloidogyne incognita
Meloidogyne incognita
Meloidogyne incognita
Meloidogyne incognita
Meloidogyne incognita
Meloidogyne incognita
Meloidogyne incognita
Meloidogyne incognita
Meloidogyne incognita
Meloidogyne incognita
Meloidogyne incognita
Meloidogyne incognita
Meloidogyne incognita
Meloidogyne incognita
Meloidogyne javanica
Meloidogyne javanica
Meloidogyne incognita
Meloidogyne incognita
Meloidogyne incognita
Meloidogyne luci
Meloidogyne incognita
Meloidogyne incognita
Meloidogyne incognita
Meloidogyne arenaria
96.5 / 96
100 / 100
0 / 70
88.2 / 91
98.9 / 100
100 / 99
84.1 / 94
99.6 / 100
33.4 / 68
80.8 / 97
0 / 62
100 / 100
99.9 / 100
99.7 / 100
0 / 3
0 / 4
86.4 / 83
0 / 7
0 / 47
0 / 8
0 / 3
0 / 6
73.4 / 86
0 / 7
74.8 / 87
0 / 34
0 / 4
74.6 / 94
0 / 4
0 / 3
0 / 3
86 / 97
87.4 / 97
85.8 / 95
0 / 6
0 / 76
84.1 / 95
0 / 3
84.2 / 75
0 / 16
0 / 75
0 / 7
0 / 5

# ND1

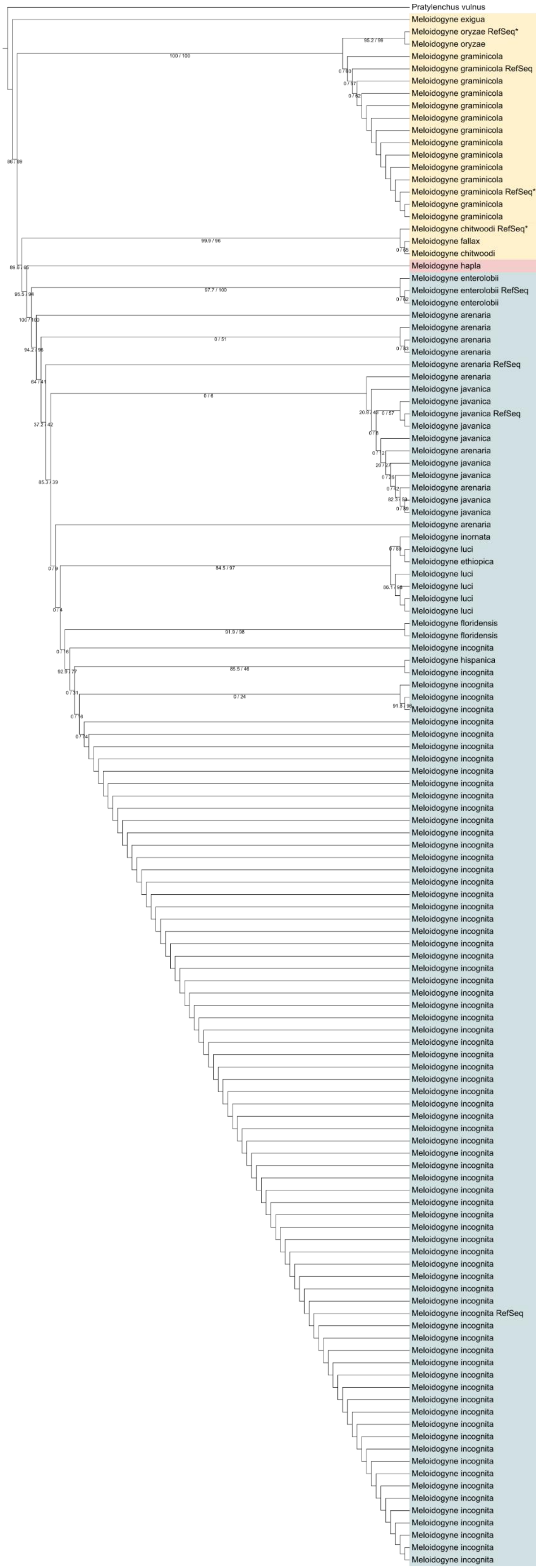


Pratylenchus vulnus
Meloidogyne exigua
Meloidogyne oryzae RefSeq*
Meloidogyne oryzae
Meloidogyne graminicola
Meloidogyne graminicola RefSeq
Meloidogyne graminicola
Meloidogyne graminicola
Meloidogyne graminicola
Meloidogyne graminicola
Meloidogyne graminicola
Meloidogyne graminicola
Meloidogyne graminicola
Meloidogyne graminicola
Meloidogyne graminicola
Meloidogyne graminicola RefSeq*
Meloidogyne graminicola
Meloidogyne graminicola
Meloidogyne chitwoodi RefSeq*
Meloidogyne fallax
Meloidogyne chitwoodi
Meloidogyne hapla
Meloidogyne enterolobii
Meloidogyne enterolobii RefSeq
Meloidogyne enterolobii
Meloidogyne arenaria
Meloidogyne arenaria
Meloidogyne arenaria
Meloidogyne arenaria
Meloidogyne arenaria RefSeq
Meloidogyne arenaria
Meloidogyne javanica
Meloidogyne javanica
Meloidogyne javanica RefSeq
Meloidogyne javanica
Meloidogyne javanica
Meloidogyne arenaria
Meloidogyne javanica
Meloidogyne javanica
Meloidogyne arenaria
Meloidogyne javanica
Meloidogyne javanica
Meloidogyne arenaria
Meloidogyne inornata
Meloidogyne luci
Meloidogyne ethiopica
Meloidogyne luci
Meloidogyne luci
Meloidogyne luci
Meloidogyne luci
Meloidogyne floridensis
Meloidogyne floridensis
Meloidogyne incognita
Meloidogyne hispanica
Meloidogyne incognita
Meloidogyne incognita
Meloidogyne incognita
Meloidogyne incognita
Meloidogyne incognita
Meloidogyne incognita
Meloidogyne incognita
Meloidogyne incognita
Meloidogyne incognita
Meloidogyne incognita
Meloidogyne incognita
Meloidogyne incognita
Meloidogyne incognita
Meloidogyne incognita
Meloidogyne incognita
Meloidogyne incognita
Meloidogyne incognita
Meloidogyne incognita
Meloidogyne incognita
Meloidogyne incognita
Meloidogyne incognita
Meloidogyne incognita
Meloidogyne incognita
Meloidogyne incognita
Meloidogyne incognita
Meloidogyne incognita
Meloidogyne incognita
Meloidogyne incognita
Meloidogyne incognita
Meloidogyne incognita
Meloidogyne incognita
Meloidogyne incognita
Meloidogyne incognita
Meloidogyne incognita
Meloidogyne incognita
Meloidogyne incognita
Meloidogyne incognita
Meloidogyne incognita
Meloidogyne incognita
Meloidogyne incognita
Meloidogyne incognita
Meloidogyne incognita
Meloidogyne incognita
Meloidogyne incognita
Meloidogyne incognita
Meloidogyne incognita
Meloidogyne incognita
Meloidogyne incognita
Meloidogyne incognita
Meloidogyne incognita
Meloidogyne incognita
Meloidogyne incognita
Meloidogyne incognita RefSeq
Meloidogyne incognita
Meloidogyne incognita
Meloidogyne incognita
Meloidogyne incognita
Meloidogyne incognita
Meloidogyne incognita
Meloidogyne incognita
Meloidogyne incognita
Meloidogyne incognita
Meloidogyne incognita
Meloidogyne incognita
Meloidogyne incognita
Meloidogyne incognita
Meloidogyne incognita
Meloidogyne incognita
Meloidogyne incognita
Meloidogyne incognita
Meloidogyne incognita
Meloidogyne incognita
Meloidogyne incognita
95.2 / 99
100 / 100
0 / 60
0 / 57
0 / 62
86 / 69
99.9 / 96
0 / 65
89.6 / 65
97.7 / 100
95.5 / 94
0 / 62
100 / 100
0 / 51
0 / 83
94.2 / 96
64 / 41
0 / 6
20.8 / 43
0 / 57
37.2 / 42
0 / 8
0 / 12
20 / 27
0 / 26
85.3 / 39
0 / 42
82.3 / 59
0 / 89
0 / 89
0 / 9
84.5 / 97
86.1 / 98
0 / 4
91.9 / 98
0 / 16
85.5 / 46
92.9 / 77
0 / 31
0 / 24
91.8 / 98
0 / 16
0 / 74


# ND2

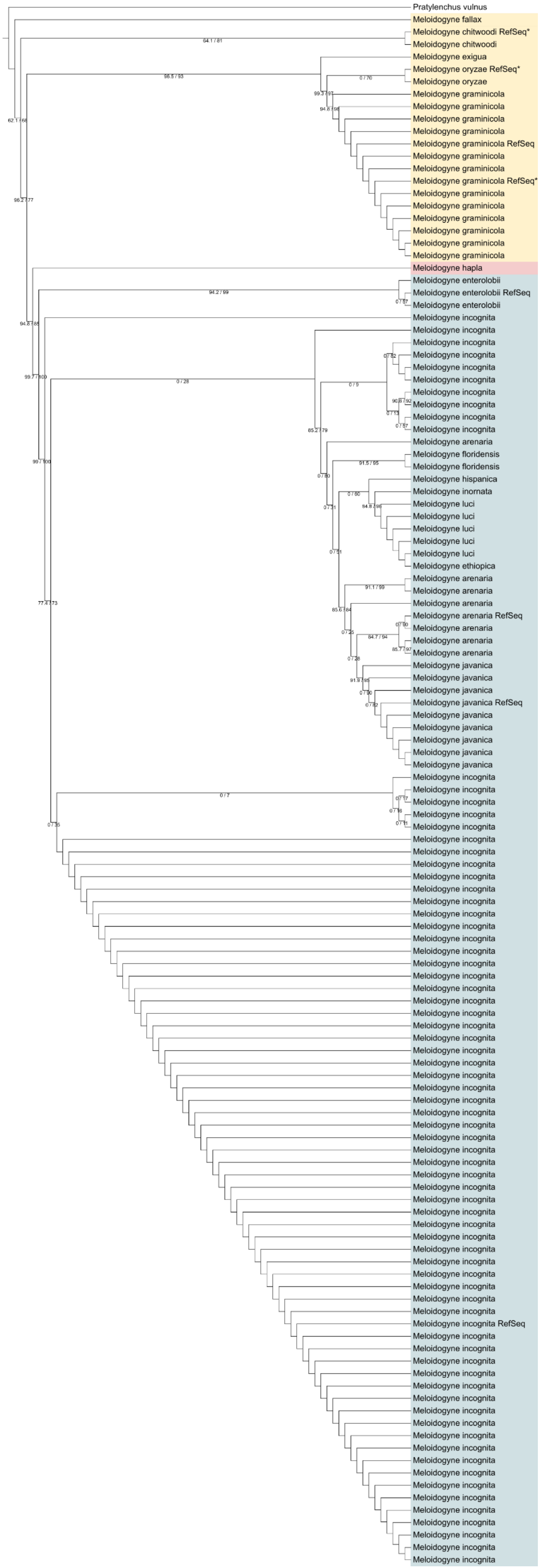


Pratylenchus vulnus
Meloidogyne fallax
Meloidogyne chitwoodi RefSeq*
Meloidogyne chitwoodi
Meloidogyne exigua
Meloidogyne oryzae RefSeq*
Meloidogyne oryzae
Meloidogyne graminicola
Meloidogyne graminicola
Meloidogyne graminicola
Meloidogyne graminicola
Meloidogyne graminicola RefSeq
Meloidogyne graminicola
Meloidogyne graminicola
Meloidogyne graminicola RefSeq*
Meloidogyne graminicola
Meloidogyne graminicola
Meloidogyne graminicola
Meloidogyne graminicola
Meloidogyne graminicola
Meloidogyne graminicola
Meloidogyne hapla
Meloidogyne enterolobii
Meloidogyne enterolobii RefSeq
Meloidogyne enterolobii
Meloidogyne incognita
Meloidogyne incognita
Meloidogyne incognita
Meloidogyne incognita
Meloidogyne incognita
Meloidogyne incognita
Meloidogyne incognita
Meloidogyne incognita
Meloidogyne incognita
Meloidogyne incognita
Meloidogyne arenaria
Meloidogyne floridensis
Meloidogyne floridensis
Meloidogyne hispanica
Meloidogyne inornata
Meloidogyne luci
Meloidogyne luci
Meloidogyne luci
Meloidogyne luci
Meloidogyne luci
Meloidogyne ethiopica
Meloidogyne arenaria
Meloidogyne arenaria
Meloidogyne arenaria
Meloidogyne arenaria RefSeq
Meloidogyne arenaria
Meloidogyne arenaria
Meloidogyne arenaria
Meloidogyne javanica
Meloidogyne javanica
Meloidogyne javanica
Meloidogyne javanica RefSeq
Meloidogyne javanica
Meloidogyne javanica
Meloidogyne javanica
Meloidogyne javanica
Meloidogyne javanica
Meloidogyne incognita
Meloidogyne incognita
Meloidogyne incognita
Meloidogyne incognita
Meloidogyne incognita
Meloidogyne incognita
Meloidogyne incognita
Meloidogyne incognita
Meloidogyne incognita
Meloidogyne incognita
Meloidogyne incognita
Meloidogyne incognita
Meloidogyne incognita
Meloidogyne incognita
Meloidogyne incognita
Meloidogyne incognita
Meloidogyne incognita
Meloidogyne incognita
Meloidogyne incognita
Meloidogyne incognita
Meloidogyne incognita
Meloidogyne incognita
Meloidogyne incognita
Meloidogyne incognita
Meloidogyne incognita
Meloidogyne incognita
Meloidogyne incognita
Meloidogyne incognita
Meloidogyne incognita
Meloidogyne incognita
Meloidogyne incognita
Meloidogyne incognita
Meloidogyne incognita
Meloidogyne incognita
Meloidogyne incognita
Meloidogyne incognita
Meloidogyne incognita
Meloidogyne incognita
Meloidogyne incognita
Meloidogyne incognita
Meloidogyne incognita
Meloidogyne incognita
Meloidogyne incognita
Meloidogyne incognita
Meloidogyne incognita RefSeq
Meloidogyne incognita
Meloidogyne incognita
Meloidogyne incognita
Meloidogyne incognita
Meloidogyne incognita
Meloidogyne incognita
Meloidogyne incognita
Meloidogyne incognita
Meloidogyne incognita
Meloidogyne incognita
Meloidogyne incognita
Meloidogyne incognita
Meloidogyne incognita
Meloidogyne incognita
Meloidogyne incognita
Meloidogyne incognita
Meloidogyne incognita
Meloidogyne incognita
Meloidogyne incognita
64.1 / 81
96.5 / 93
0 / 70
99.3 / 97
94.8 / 98
62.1 / 68
96.2 / 77
94.2 / 99
0 / 57
94.8 / 85
0 / 82
99.7 / 100
0 / 28
0 / 9
90.8 / 92
0 / 13
0 / 57
85.2 / 79
99 / 100
91.5 / 95
0 / 80
0 / 60
0 / 31
84.8 / 96
0 / 51
91.1 / 99
77.4 / 73
85.6 / 84
0 / 90
0 / 25
84.7 / 94
85.7 / 97
0 / 28
91.9 / 95
0 / 90
0 / 82
0 / 7
0 / 17
0 / 16
0 / 11
0 / 35
